# How Frequency and Type of Early Life Adversities Shape Psychopathology Symptoms and Gray Matter Volume Across Early Adolescence

**DOI:** 10.64898/2026.12.23.776217

**Authors:** Amanda C. Del Giacco, Michael A. Rosario, Hedyeh Ahmadi, Carlos Cardenas-Iniguez, Katharina Kircanski, Megan M. Herting

## Abstract

**Background:** Youth experiencing early life adversity (ELA) face elevated mental health disorder risk, and changes in underlying neurobiology may increase incidence. Threat-related ELAs may affect emotion circuitry, while deprivation-related ELAs affect cognitive development. However, prior research largely fails to capture dynamic changes in ELA and their impact on brain development.

**Methods:** Longitudinal changes in ELA frequency and type and their associations with psychopathology symptoms and gray matter volume (GMV) were examined in the Adolescent Brain Cognitive Development Study cohort (N=9,767; ages 9-15; 47% female). Measures included up to 4 years of ELA frequency and type (10 categories), internalizing and externalizing symptoms, and 2 years of corticolimbic and frontoparietal GMV. Linear mixed-effects models characterized ELA changes over time and ELA-by-Age effects on mental health and brain development, adjusting for sociodemographics.

**Results:** ELA frequency increased with age, although age patterns differed across ELA types. Most ELA types were associated with higher internalizing and externalizing symptoms, particularly at younger ages. Greater ELA frequency was associated with steeper frontoparietal GMV declines and attenuated right hippocampal growth with age. ELA type associations with GMV were sparse, uniformly negative, and did not clearly follow the threat–deprivation distinction.

**Conclusions:** Results underscore the importance of studying ELA longitudinally. ELA types followed distinct patterns across early adolescence. Younger children experiencing ELAs present with greater psychopathology symptoms, and both ELA frequency and type are associated with the development of GMV in early adolescence. Understanding these impacts can inform developmentally appropriate interventions and policies and may help explain how to buffer against adversity-related stress.

## Introduction

Approximately one in five youth has a diagnosed mental or behavioral health concern (1–3), with early life adversities (ELAs) within the family context (e.g., abuse, neglect, caregiver mental illness, or incarceration) substantially increasing risk for mental health disorders (4, 5). ELAs are common, with 80% of adolescents reporting at least one, and 20% reporting four or more (6), underscoring their potential role in youth mental health concerns. Heightened neuroplasticity during this developmental window may render the brain vulnerable to ELAs’ effects but may also represent an optimal window for intervention (7–9). Because many ELAs occur within the caregiving environment and family-stabilizing interventions (10–13) can mitigate their effects on mental health (14) and brain development (15), ELAs may be a modifiable target for early intervention.

Cumulative ELA measures (16, 17) represent one approach, in which a greater number of life stressors is associated with greater global psychopathology symptoms (5, 18, 19), in a dose-dependent manner (20). However, cumulative approaches collapse across adversity types, limiting their capacity to elucidate specific underlying mechanisms. Theoretical models propose that threat- and deprivation-related ELAs engage distinct cognitive, emotional, and neural processes (21–23). Consistent with this framework, threat-related ELAs (e.g., physical and sexual abuse) have been associated with heightened fear and emotional reactivity (21, 24), characteristic of internalizing disorders (25, 26), whereas deprivation-related ELAs (e.g., emotional and physical neglect) have been linked to cognitive language impairments (27–29), behavioral dysregulation (27), and executive functioning weaknesses (30, 31), characteristic of externalizing disorders (14, 32, 33). However, others find that all ELAs are associated broadly with greater psychiatric symptoms (5, 34), or report both overlap and distinct ELA type-to-psychopathology relationships (18, 35–37), so the mapping of adversity types onto distinct symptom profiles remains unclear. Moreover, prior research has largely been cross-sectional in nature. Yet, early childhood is characterized by heavy reliance on the home environment, whereas adolescents increasingly engage with peers and navigate their neighborhoods independently. Thus, certain ELA types may be differentially impactful depending on when they occur (e.g., physical neglect is closely tied to reliance on caregivers at younger ages) (9, 29, 38). Together, cumulative and type-specific approaches offer complementary insights, yet few studies have examined how ELA exposure changes over time, and single-timepoint assessments may miss children’s evolving exposure during this period of heightened neuroplasticity. Assessing ELA at a single time point may not adequately capture children’s evolving exposure to adversity or the dynamic processes of neuroplasticity that characterize this unique developmental period.

Neurobiological investigations have yielded more consistent results, demonstrating that cumulative ELA is associated with alterations in brain development (39, 40) and that corticolimbic and frontoparietal circuits are differently vulnerable to threat- versus deprivation-related adversities (21, 41–43). Higher ELA frequency is associated with decreased gray matter volume (GMV) in the amygdala (AMYG), hippocampus (HIPP), and prefrontal areas (32, 40, 44–46). Timing may be important because these systems mature at different rates; subcortical GMV generally increases through childhood and peaks in adolescence, whereas frontal regions undergo prolonged GMV reductions into early adulthood (47–52). Threat-related ELAs may accelerate corticolimbic development to facilitate quicker threat detection for safety (22, 53), while deprivation-related ELAs may contribute to greater frontoparietal GMV reductions through excessive pruning due to low cognitive stimulation (54, 55).

Evidence partially supports this distinction, with threat-related ELAs associated with smaller GMV in corticolimbic areas (e.g., AMYG, HIPP, and ventromedial prefrontal cortex (PFC)) (41, 56, 57), and deprivation-related ELAs associated with smaller GMV in frontoparietal areas (e.g., superior, middle, inferior, and supramarginal gyri) (58–60). Yet, few studies have examined ELAs longitudinally in relation to brain development (61–63), and much of this evidence comes from severe forms of ELA (e.g., institutional rearing) (59), leaving it unclear whether more common ELAs exert immediate, delayed, or lifelong effects.

The present study longitudinally examined ELAs in relation to the development of mental health symptoms and brain structure in the Adolescent Brain Cognitive Development (ABCD)® Study cohort (64–66). Our objectives were to 1) characterize the course of total ELA frequency and distinct ELA types throughout early adolescence and examine how ELA frequency and type relate to trajectories of 2) psychopathology symptoms and 3) brain development. Based on the prevalence of ELA during this developmental window (67, 68), we hypothesized that ELA frequency would increase over time (36, 69) and that ELA type would vary by age (18). Second, we hypothesized that higher ELA frequency would be associated with greater internalizing and externalizing symptoms (5, 18), more strongly in late childhood than in adolescence (13, 38), as children rely more heavily on caregivers. We also hypothesized that ELA types would be associated with distinct symptom trajectories (22, 24), following threat-versus-deprivation theories (i.e., threat-related ELA associated with internalizing symptoms, and deprivation-related ELA associated with externalizing symptoms) (18, 30, 36). Finally, we expected higher ELA frequency to be associated with altered GMV development (42, 70) across corticolimbic and frontoparietal brain regions, with threat-related ELAs more strongly related to corticolimbic region changes (46, 56, 71) and deprivation-related ELAs to frontoparietal region changes (54, 72).

## Methods and Materials

### Data Description

The present study used data from the ABCD Study 5.1 data release (https://nda.nih.gov/study.html?id=2313). The ABCD Study is a 10-year longitudinal study that enrolled over 11,800 children (ages 9 to 10 years) from 21 study sites across the United States via elementary school recruitment and state twin birth registries (66) (**Supplemental Methods**). Caregivers provided written informed consent, and youth provided written assent; procedures were approved by the central Institutional Review Board at the University of California, San Diego, and local site boards (64–66). We used sociodemographic and mental health symptom data from baseline through the 3-year visit, and biennial MRI data from the baseline and 2-year visits (inclusion/exclusion criteria: **Figure S1**).

### Early Life Adversity (ELA)

A systematic review of ABCD papers (73) was used to develop an ELA construct aligned with the well-validated 10-item adverse childhood experiences (ACEs) questionnaire (19) covering ten different adversities (**Figure 1**). ELA scores were generated from nine youth- and caregiver-reported assessments administered at varying time points, all of which were collected at baseline (see **Supplemental Methods** and **Figure S2**). As previously published (73), each ELA type (0 = ‘not exposed’ or 1 = ‘exposed’) was assigned a ‘1’ if either child or caregiver endorsed any variable in that domain and, once endorsed, was carried forward to subsequent waves. Total ELA frequency (0–10) was the sum of ELA type endorsements.

**Figure 1.**
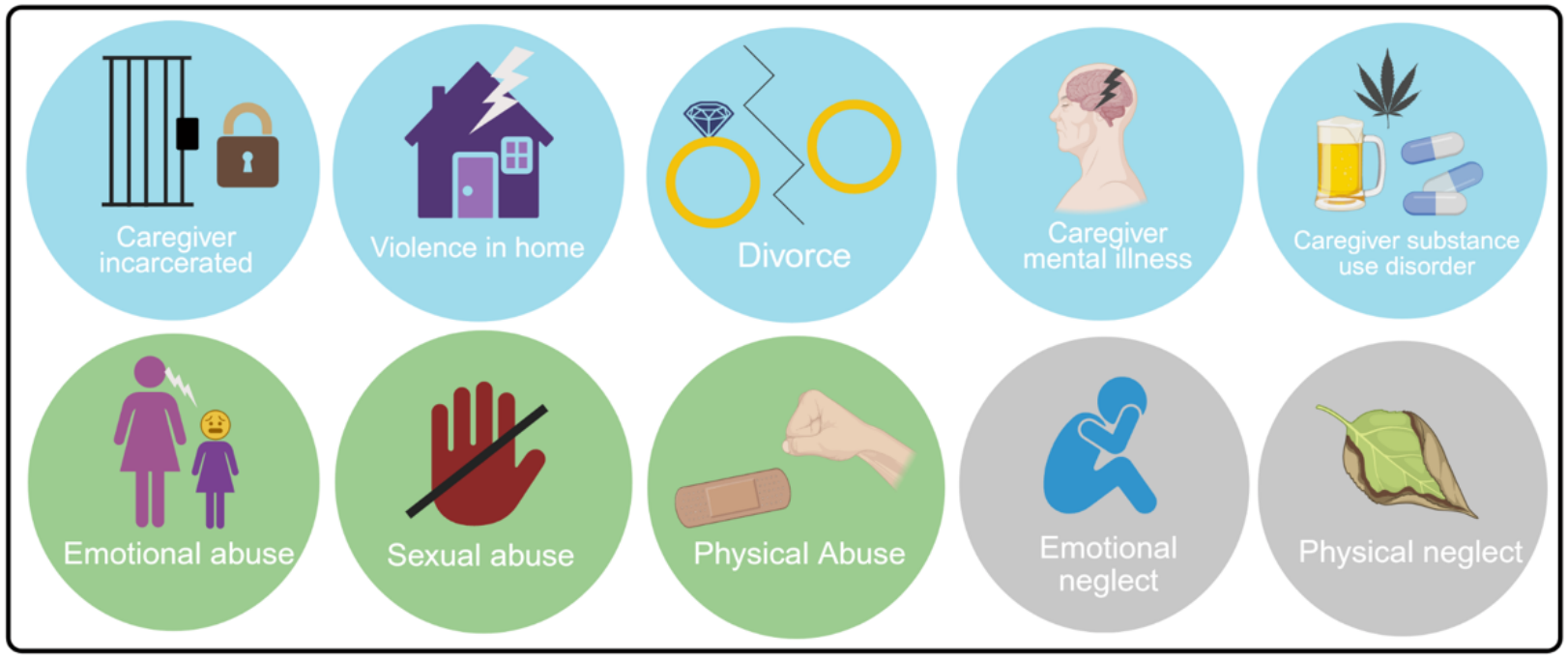
Early life adversity types. Visual representation of the ten early life adversity (ELA) types within the ABCD Study cohort, created with BioRender and adapted from Breslin et al., 2025, grouped by the original adverse childhood experiences (ACEs) categories: abuse (green), neglect (gray), and household dysfunction (blue).

### Youth Psychopathology Symptoms

The Child Behavior Checklist (CBCL) (74) is a 113-item caregiver-reported questionnaire, collected annually, rating youth emotional and behavioral symptoms over the past 6 months (0 = “not true” to 2 = “very true or often true”); raw internalizing and externalizing scores were used. The CBCL shows good test-retest reliability (Internalizing *r* = 0.91; Externalizing *r* = 0.92) and internal consistency (Cronbach’s *α* = 0.90–0.94) (75).

### Gray Matter Volume (GMV)

Tabulated structural MRI data, collected every two years with methods harmonized across sites and 3T scanner platforms (Siemens Prisma, General Electric, and Philips) (76, 77), were used. Images were preprocessed with standardized ABCD pipelines (77); cortical surface reconstruction and subcortical segmentation were completed using FreeSurfer (v.7.1) (78). Cortical regions of interest (ROIs; mm^3^) were defined using the Desikan-Killiany Atlas (79), and subcortical regions were derived from FreeSurfer’s automated subcortical segmentation (aseg) (78). To test theoretical differences across frontoparietal and corticolimbic networks as a function of ELA, analyses focused on 28 GMV ROIs across 14 bilateral corticolimbic regions (HIPP, AMYG, rostral and caudal anterior cingulate cortex (rACC, cACC), medial orbitofrontal (mOFC)) and frontoparietal regions (superior frontal gyrus (SFG), rostral and caudal middle frontal gyrus (rMFG, cMFG), inferior frontal pars opercularis (pOp), pars triangularis (pTri), and pars orbitalis (pOrb), inferior and superior parietal lobule (IPL, SPL), and supramarginal gyrus (SMG) (42, 80, 81); **Figure S3**).

### Statistical Analyses

All analyses were performed using R (Version 4.5.1) (82). Linear mixed-effects models (LMEs) were used for ELA frequency and GMV outcomes, a binomial generalized linear mixed-effects model (GLMM) for ELA type exposure (0/1), and negative binomial GLMMs for overdispersed psychopathology symptom counts; all models were selected using model fit comparisons (**Supplemental Methods** and **Tables S1-3**). Models were fit using lme4 and lmerTest (83), and glmmTMB (84). All models included fixed effects for age (centered at 9 years), sex assigned at birth, race/ethnicity, time-varying household income, time-varying highest parental education, and random intercepts for study site and participant. Random slopes for age were included in the ELA frequency and psychopathology models, but not in the ELA type model (singular fit) or GMV models (two imaging time points). For LMEs, standardized β coefficients were computed after model fitting (post-hoc standardization via the effectsize/parameters packages) (85); binomial coefficients were exponentiated to odds ratios (ORs); and negative binomial coefficients were exponentiated to incidence rate ratios (IRRs). Main effects reflect the associations at age 9, and ELA × Age effects reflect the change in these associations per year. Effects are reported with 95% confidence intervals (CI) and false discovery rate (FDR)-corrected *p*-values (Benjamini–Hochberg; FDR-p < .05), corrected across fixed-effect terms within each ELA and CBCL model, and across the 28 *a priori* regions (or 84 for whole-brain) for each GMV effect.

First, ELA frequency was modeled as a function of age using an LME with a participant-level random slope for age, to characterize development of cumulative ELA. Next, to examine changes in the prevalence of ELA types, a binomial GLMM modeled cumulative endorsement (0/1) of each ELA type as a function of an ELA Type-by-Age interaction. Then, to test whether ELA predicted psychopathology and whether these associations varied with age, separate negative binomial GLMMs were estimated for CBCL internalizing and externalizing raw scores, including an Age-by-Sex interaction and either an ELA Frequency-by-Age interaction or all ten ELA types and their interactions with age, entered simultaneously to estimate the unique association of each type while accounting for their co-occurrence. Significant interactions were followed up with post-hoc estimated marginal means and simple slopes, averaging over covariates. Finally, separate LMEs were estimated for each of the 28 *a priori* ROIs with the same ELA terms and additional covariates for handedness, scanner manufacturer, and scanner serial number. For each ROI, interaction models were compared with main-effects models using likelihood ratio tests (FDR-corrected across regions); when the interaction did not improve model fit, the main-effects model was retained to characterize age-independent associations. Exploratory analyses were repeated across the whole brain (68 cortical and 16 subcortical regions).

## Results

### Sample and Descriptives

Sample characteristics are shown in **Table 1**. The analytic sample included 9,767 participants at baseline (47.4% assigned female at birth, mean age = 9.9 years, SD = 0.62; **Supplemental Methods**), approximately 50% non-Hispanic White, broadly from higher-income (38% to 45% ≥ $100,000) and higher-education households (59% to 62% with bachelor’s or postgraduate degrees). The analytic sample closely resembled the full ABCD cohort at each wave on all demographic and study variables (all standardized mean differences ≤ .03; **Table S4**)

**Table 1.** Characteristics of the sample across waves.

|  | **Baseline** | **Year 1** | **Year 2** | **Year 3** |
|---|---|---|---|---|
| **N** | 9767 | 9202 | 9017 | 8472 |
| **Sex assigned at birth N (%)** |  |  |  |  |
| Female | 4631 (47.4%) | 4346 (47.2%) | 4246 (47.1%) | 3977 (46.9%) |
| Male | 5136 (52.6%) | 4856 (52.8%) | 4771 (52.9%) | 4495 (53.1%) |
| **Age (years)** |  |  |  |  |
| Mean (SD) | 9.92 (0.62) | 10.92 (0.63) | 12.00 (0.66) | 12.92 (0.64) |
| **Race/ethnicity N (%)** |  |  |  |  |
| Asian/Other | 1250 (12.8%) | 1174 (12.8%) | 1151 (12.8%) | 1080 (12.7%) |
| Black (non-Hispanic) | 1482 (15.2%) | 1324 (14.4%) | 1299 (14.4%) | 1123 (13.3%) |
| Hispanic | 2087 (21.4%) | 1916 (20.8%) | 1872 (20.8%) | 1793 (21.2%) |
| White (non-Hispanic) | 4947 (50.7%) | 4787 (52.0%) | 4695 (52.1%) | 4475 (52.8%) |
| **Highest caregiver education N (%)** |  |  |  |  |
| < HS Diploma | 510 (5.2%) | 447 (4.9%) | 424 (4.7%) | 375 (4.4%) |
| HS Diploma/GED | 963 (9.9%) | 804 (8.7%) | 861 (9.5%) | 731 (8.6%) |
| Some College | 2543 (26.0%) | 2381 (25.9%) | 2175 (24.1%) | 1927 (22.7%) |
| Bachelor’s degree | 2424 (24.8%) | 2301 (25.0%) | 2264 (25.1%) | 2116 (25.0%) |
| Post Graduate Degree | 3316 (34.0%) | 3241 (35.2%) | 3220 (35.7%) | 3114 (36.8%) |
| Missing/Refused | 11 (0.1%) | 28 (0.3%) | 73 (0.8%) | 209 (2.5%) |
| **Household income N (%)** |  |  |  |  |
| <\$50K | 2726 (27.9%) | 2378 (25.8%) | 2124 (23.6%) | 1808 (21.3%) |
| ≥\$50K to <\$100K | 2515 (25.7%) | 2314 (25.1%) | 2195 (24.3%) | 1986 (23.4%) |
| ≥\$100K | 3673 (37.6%) | 3803 (41.3%) | 3894 (43.2%) | 3785 (44.7%) |
| Missing/Refused to Answer | 853 (8.7%) | 707 (7.7%) | 804 (8.9%) | 893 (10.5%) |
| **ELA Frequency** |  |  |  |  |
| Total Mean (SD) | 1.46 (1.49) | 1.86 (1.66) | 2.27 (1.80) | 2.51 (1.85) |
| **ELA type N (%)** |  |  |  |  |
| Emotional abuse | 1876 (19.2%) | 2694 (29.3%) | 3497 (38.8%) | 3994 (47.1%) |
| Physical abuse | 160 (1.6%) | 152 (1.7%) | 238 (2.6%) | 211 (2.5%) |
| Sexual abuse | 181 (1.9%) | 168 (1.8%) | 220 (2.4%) | 204 (2.4%) |
| Parental divorce | 2000 (20.5%) | 2338 (25.4%) | 2758 (30.6%) | 2734 (32.3%) |
| Violence in the home | 768 (7.9%) | 705 (7.7%) | 884 (9.8%) | 787 (9.3%) |
| Parental incarceration | 1191 (12.2%) | 1737 (18.9%) | 2297 (25.5%) | 2398 (28.3%) |
| Caregiver mental illness | 3589 (36.7%) | 3988 (43.3%) | 4453 (49.4%) | 4486 (53.0%) |
| Emotional neglect | 213 (2.2%) | 291 (3.2%) | 287 (3.2%) | 584 (6.9%) |
| Physical neglect | 1579 (16.2%) | 2048 (22.3%) | 2305 (25.6%) | 2291 (27.0%) |
| Caregiver substance use disorder | 2600 (26.6%) | 2987 (32.5%) | 3556 (39.4%) | 3587 (42.3%) |
| **Child Behavior Checklist (CBCL)** |  |  |  |  |
| Internalizing Mean (SD) | 5.17 (5.58) | 5.27 (5.65) | 5.06 (5.70) | 5.29 (6.05) |
| Externalizing Mean (SD) | 4.52 (5.90) | 4.24 (5.65) | 3.97 (5.55) | 3.97 (5.51) |

*Note.* Demographic characteristics presented in Table 1 are for the full analytic sample (N = 9,767 participants at baseline) with early life adversity and psychopathology data at each study wave. Because data availability varied by outcome, final analytic samples differed by aim: Aim 1 (ELA frequency/type over time), N = 9,442; Aim 2 (ELA predicting psychopathology), N = 9,441; Aim 3 (ELA predicting brain structure), N = 8,472. “Other” race and ethnicity category includes participants who were identified by their parents as American Indian/Native American or Alaska Native; Asian Indian, Chinese, Filipino, Japanese, Korean, Vietnamese, or other Asian; Native Hawaiian, Guamanian, Samoan, or other Pacific Islander; or other race. ELA types are not mutually exclusive, so a participant can be counted under more than one type.
*Abbreviations.* SD, Standard deviation; HS, high school; GED, General Educational Development Test; ELA, Early Life Adversity; CBCL, Child Behavior Checklist.

### ELA Frequency Over Time

Cumulative ELA frequency significantly increased with age (*β* = 0.27, FDR-*p* < .001). Relative to White youth, Asian/Other, Black, and Hispanic youth accumulated significantly more ELAs, and youth from lower-income and lower-parent-education households showed higher ELA frequency at baseline; there were no significant sex differences (**Table S5**).

### ELA Types Over Time

ELA types showed heterogeneous age-related changes, with several significant ELA Type-by-Age interactions (reference: caregiver mental health disorder; **Table S6; Figure 2**). Simple slopes showed that the odds of each ELA type increased with age (yearly OR = 1.16 to 1.71; FDR-*p*’s < .001; **Table S7**), but at different rates. Caregiver mental health disorder and caregiver substance use disorder were the most common at age 9 (estimated marginal probabilities = 30% and 18%; **Table S8**) and increased steadily. Relative to caregiver mental health disorder, emotional abuse, emotional neglect, and parental incarceration increased more steeply (ORs = 1.06 to 1.24), whereas sexual abuse, violence in the home, and physical abuse increased less steeply (ORs = 0.84 to 0.94), and their prevalence remained low (<10%; **Tables S6-8**). Emotional abuse showed the steepest increase of any ELA type (yearly OR = 1.71; ratios of yearly ORs = 1.10 to 1.48, FDR-*p*’s < .001; **Tables S7 and 9**); it was the *only* ELA type whose prevalence approached that of caregiver mental health disorder by early adolescence (**Figure 2**).

**Figure 2.**
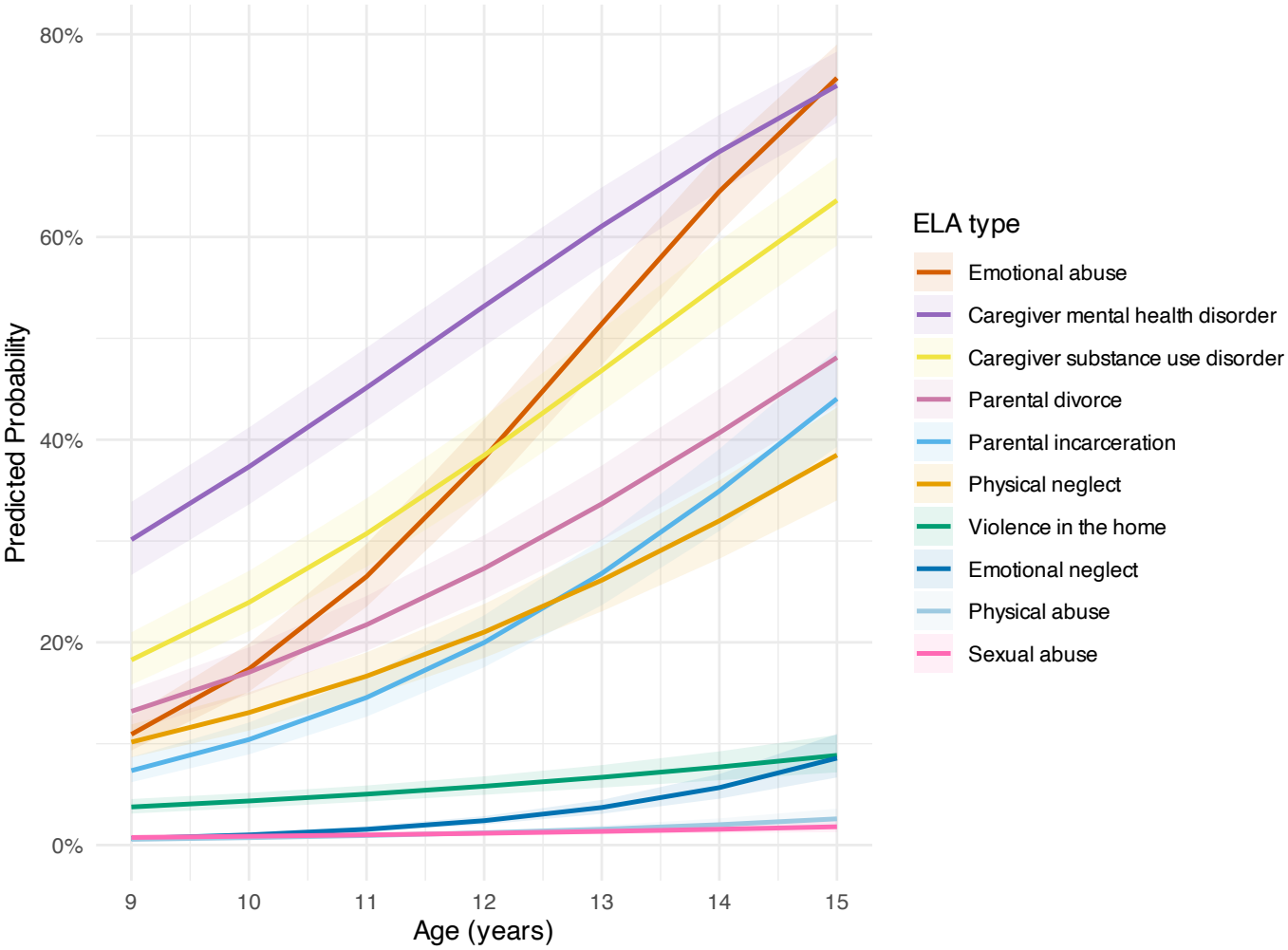
Early life adversity type prevalence over late childhood and adolescence in the ABCD Study. Model-predicted probability of exposure to each ELA type across ages 9 to 15 years. Predicted probabilities and 95% confidence intervals were estimated from the binomial (logistic) generalized linear mixed-effects model using the *emmeans* package (86), adjusting for sex, race/ethnicity, household income, and parental education. ELA types exhibited heterogeneous developmental trajectories. Caregiver mental health disorders and caregiver substance use disorders were the most common ELAs at baseline (age 9 years). Emotional abuse showed the steepest age-related increase and narrowed the gap with caregiver mental health disorders across adolescence. Each colored line represents one of the ten ELA types listed under the adversity type legend.

### ELA Frequency Associations with Psychopathology Symptoms Over Time

Significant ELA Frequency-by-Age interactions indicated that the positive association between ELA frequency and internalizing and externalizing symptoms became modestly weaker across development (IRR_int_ = 0.99, FDR-*p* <.001; IRR_ext_ = 0.99, FDR-*p* < .001; **Figure 3; Tables S10 and S11**), although ELA frequency remained significantly associated with both at every age (FDR-*p*’s < .001; **Table S12**). Females exhibited a less pronounced age-related decline in internalizing symptoms than males (Age-by-Sex: IRR_int_ = 1.078, FDR-*p* < .001), whereas the decline in externalizing symptoms did not differ by sex (IRR_ext_ = 1.02, FDR-*p* = .13).

**Figure 3.**
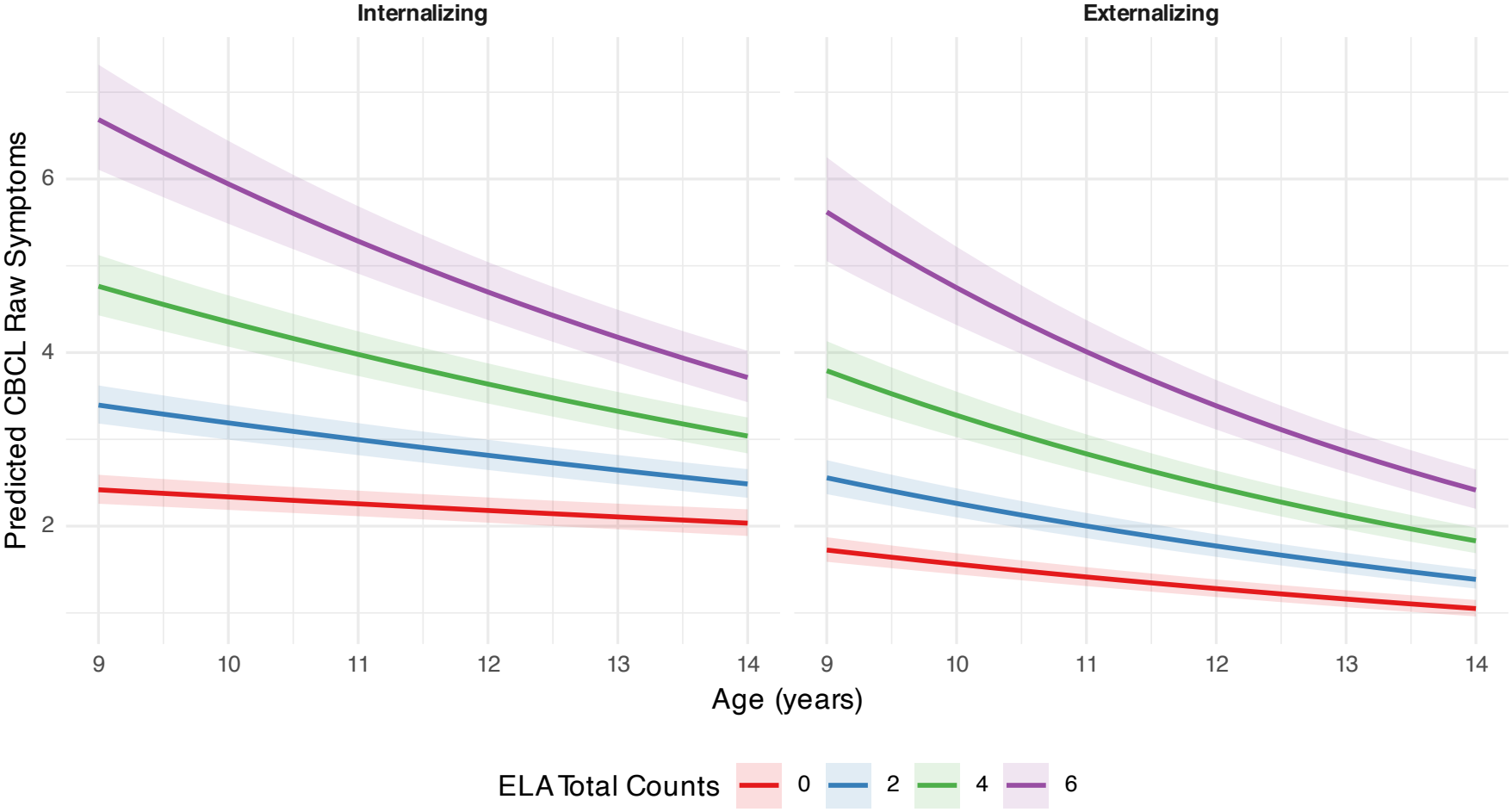
Early life adversity frequency and caregiver-reported psychopathology symptom trajectories over time. Predicted CBCL raw scores across age from the negative binomial generalized linear mixed-effects models. Plotted are the ELA frequency-by-Age interactions for internalizing (left) and externalizing symptoms (right). The colored lines, with shaded 95% confidence intervals, represent different values of ELA frequency (0, 2, 4, 6 total ELAs), with the purple lines representing the highest ELA burden group. Children with higher ELA burden showed higher psychopathology symptoms at younger ages, and this association weakened with age, centered at 9 years. Predicted values were generated using the ggemmeans() function from the ggeffects package (87), averaged over sex, race/ethnicity, household income, and parental education, with random effects set to zero and without bias correction.

### ELA Type Associations with Psychopathology Symptoms Over Time

At age 9, 8 of the 10 ELA types were associated with higher internalizing symptoms (IRRs = 1.10 to 1.45, FDR-*p*’s < .05; **Table S13; Figure 4A**). For 5 of these 8, ELA Type-by-Age interactions were not significant, indicating elevated symptoms remained among exposed youth, whereas associations for physical neglect, physical abuse, and parental incarceration were strongest at younger ages and attenuated across development (IRRs = 0.94 to 0.98, FDR-*p*’s < .05; **Tables S13 & S14; Figure 4A**). Similarly, 9 of the 10 ELA types were associated with higher externalizing symptoms at age 9 (IRRs = 1.09 to 1.43, FDR-*p*’s < .05; **Table S15**; **Figure 4B**). Seven showed only main effects, such that exposed youth had consistently higher externalizing symptoms than unexposed youth, whereas physical neglect and physical abuse showed stronger associations at younger ages (IRRs = 0.93 to 0.95, FDR-*p*’s < .05; **Table S15; Figure 4B**).

**Figure 4.**
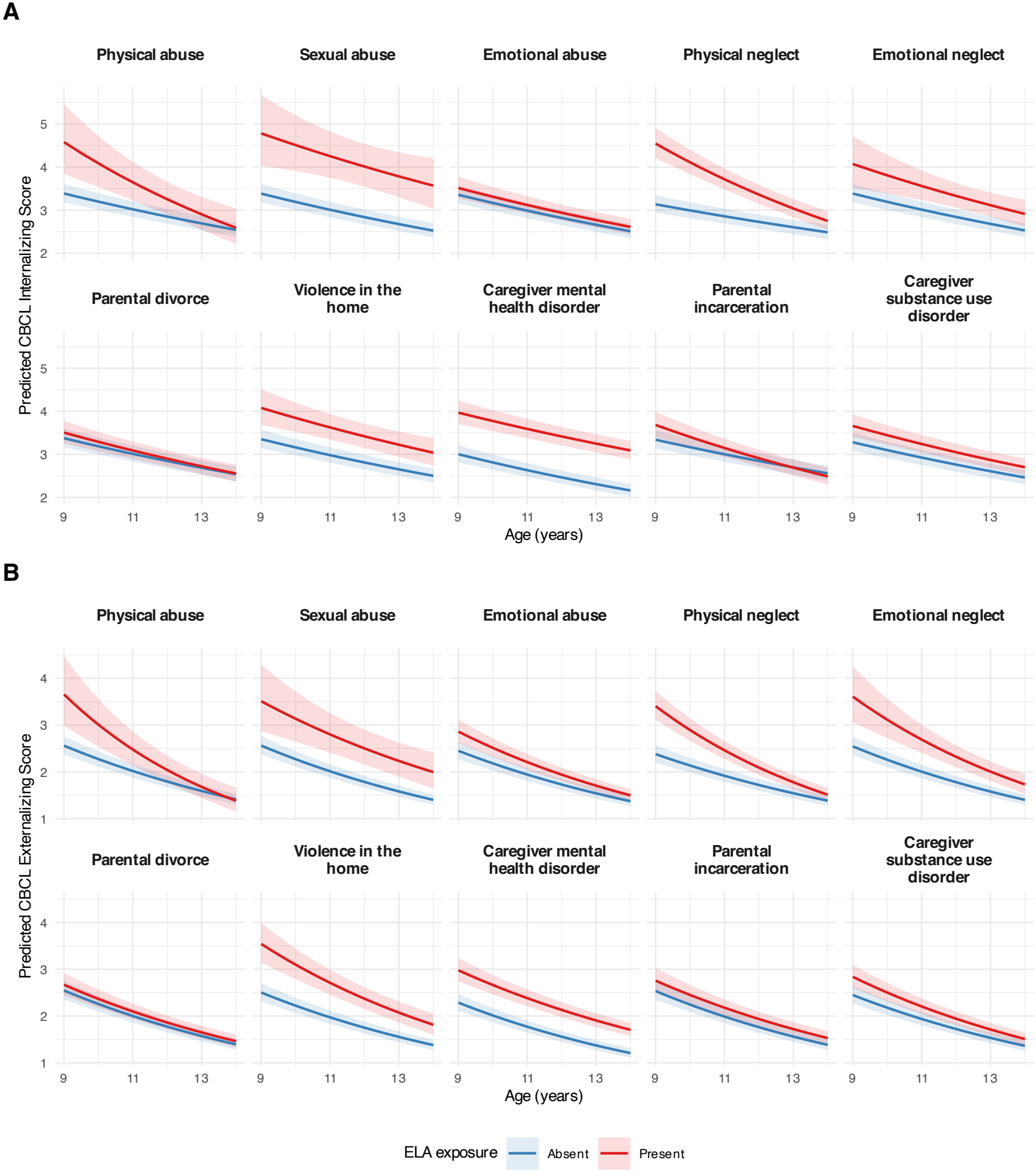
Early life adversity type-specific associations with caregiver-reported internalizing and externalizing symptoms over time. Predicted CBCL scores across age from the negative binomial generalized linear mixed-effects models. Plotted are the ELA Type-by-Age associations **A.** for internalizing (top panel) and **B.** for externalizing symptoms (bottom panel). The colored slopes, with shaded 95% confidence intervals, represent youth exposed (red = present) versus unexposed (blue = absent) to each ELA type across ages 9 to 15 years. Models included all ten ELA types, their interactions with Age, and a Sex × Age interaction. For most ELA types, exposed youth showed higher psychopathology symptoms compared to unexposed youth across age. For select types, the difference was largest at age 9 and narrowed with age (e.g., physical abuse and physical neglect for both internalizing and externalizing, and parental incarceration for internalizing), whereas for others it remained stable (e.g., parental mental illness, sexual abuse). Age was centered at 9 years old for models. Predicted values were generated using the ggemmeans() function from the ggeffects package (87), averaging over the levels of sex, race/ethnicity, household income, and parental education using equal weighting, with the other ELA types held at their sample means, random effects set to zero, and without bias correction.

### ELA Frequency Associations with GMV

Significant ELA-by-Age interactions in 13 of the 28 *a priori* ROIs revealed steeper age-related GMV reductions among youth with higher cumulative ELA in 12 frontoparietal regions (bilateral SFG, rMFG, pOp, pTri, and IPL, and left cMFG and pOrb; βs = −0.009 to −0.005, FDR-*p*’s < .05; and an attenuated age-related volume increase in the right hippocampus; **Tables S16 and S17; Figure S4**; **Figure 5A**). In the remaining regions where the interaction did not improve model fit, main-effects models showed that greater ELA frequency was associated with lower GMV (βs = −0.031 to −0.013, FDR-*p*’s < .05; **Table S16, Figure 5B**) in corticolimbic (bilateral amygdala, bilateral mOFC, and left hippocampus) and frontoparietal regions (bilateral SMG, bilateral SPL, right cMFG, and right pOrb). In whole-brain exploratory analyses (**Table S18; Figures S5 and S6**), all *a priori* effects remained significant, and ELA frequency was associated with widespread cortical (temporal, frontal, parietal, occipital) and subcortical GMV, whereas age-dependent effects were more circumscribed to temporal and frontal regions.

**Figure 5.**
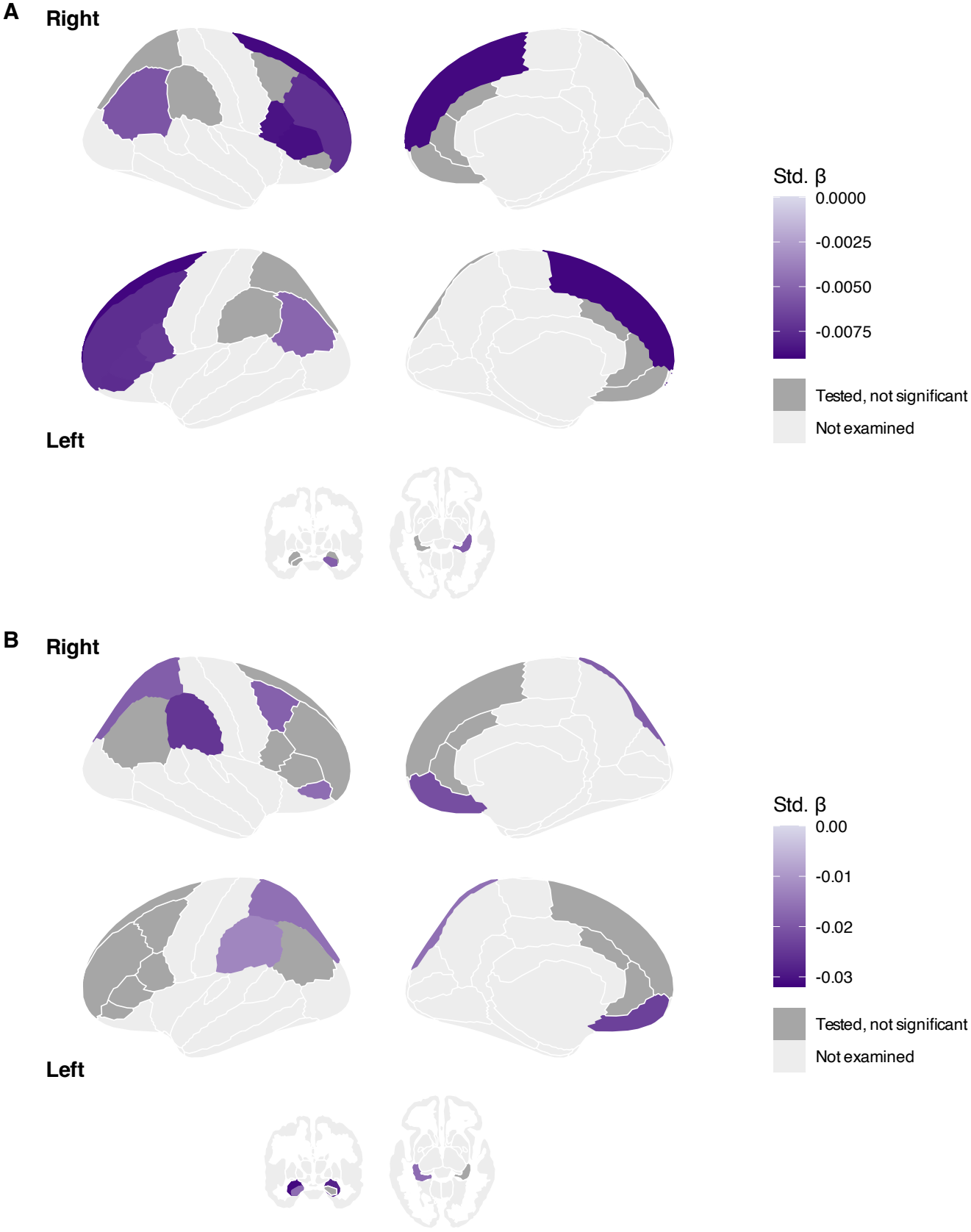
***A priori* brain regions showing significant associations between ELA frequency and gray matter volume. A.** (top panel) ELA frequency × Age interactions illustrated that higher ELA frequency was associated with steeper age-related GMV reductions in primarily frontoparietal regions (bilateral superior frontal gyrus, rostral middle frontal gyrus, pars opercularis, pars triangularis, and inferior parietal lobule; left caudal middle frontal gyrus; and left pars orbitalis) as well as attenuated age-related GMV increases in the right hippocampus. **B.** (bottom panel) Main effects of ELA frequency showed that higher ELA frequency was associated with consistently lower GMV in corticolimbic (bilateral amygdala, bilateral medial orbitofrontal cortex, and left hippocampus) and frontoparietal regions (bilateral supramarginal gyrus, bilateral superior parietal lobule, right caudal middle frontal gyrus, and right pars orbitalis). Each region is shown for its retained model (main-effects or interaction model, selected by likelihood ratio test). GMV was modeled in raw units (mm³); colors show standardized coefficients (β) for significant effects after FDR correction across the 28 *a priori* regions; darker colors indicate larger negative effects. Dark gray regions were tested but not significant; light gray regions were not examined as they were outside hypothesized regions. Top row, right hemisphere; middle row, left hemisphere; bottom row, subcortical regions.

### ELA Type Associations with GMV

One ELA Type-by-Age interaction was significant, illustrating that parental divorce was associated with steeper age-related GMV reductions in the right IPL (β = −0.006, FDR-*p* = .04, **Table S19**). In main-effects models, associations were specific to emotional abuse, emotional neglect, witnessing violence in the home, and parental incarceration, and all were negative (**Figure 6**). In corticolimbic regions, emotional neglect was associated with smaller left cACC volume (β = −0.015, FDR-*p* = .01), and parental incarceration with smaller right hippocampal volume (β = −0.015, FDR-*p* = .04). In frontoparietal regions, emotional abuse was associated with smaller GMV in left pOrb, left cMFG, and right SMG (βs = −0.016 to −0.014, FDR-*p*’s < .02), emotional neglect with smaller left rMFG volume (β = −0.022, FDR-*p* < .01), and witnessing violence in the home with smaller right rMFG volume (β = −0.023, FDR-p = .03; **Table S19**). All main effects remained significant in whole-brain analyses, which also implicated sensorimotor, insular, thalamic, temporal, and occipital regions (**Table S20 and Figure S7**).

**Figure 6.**
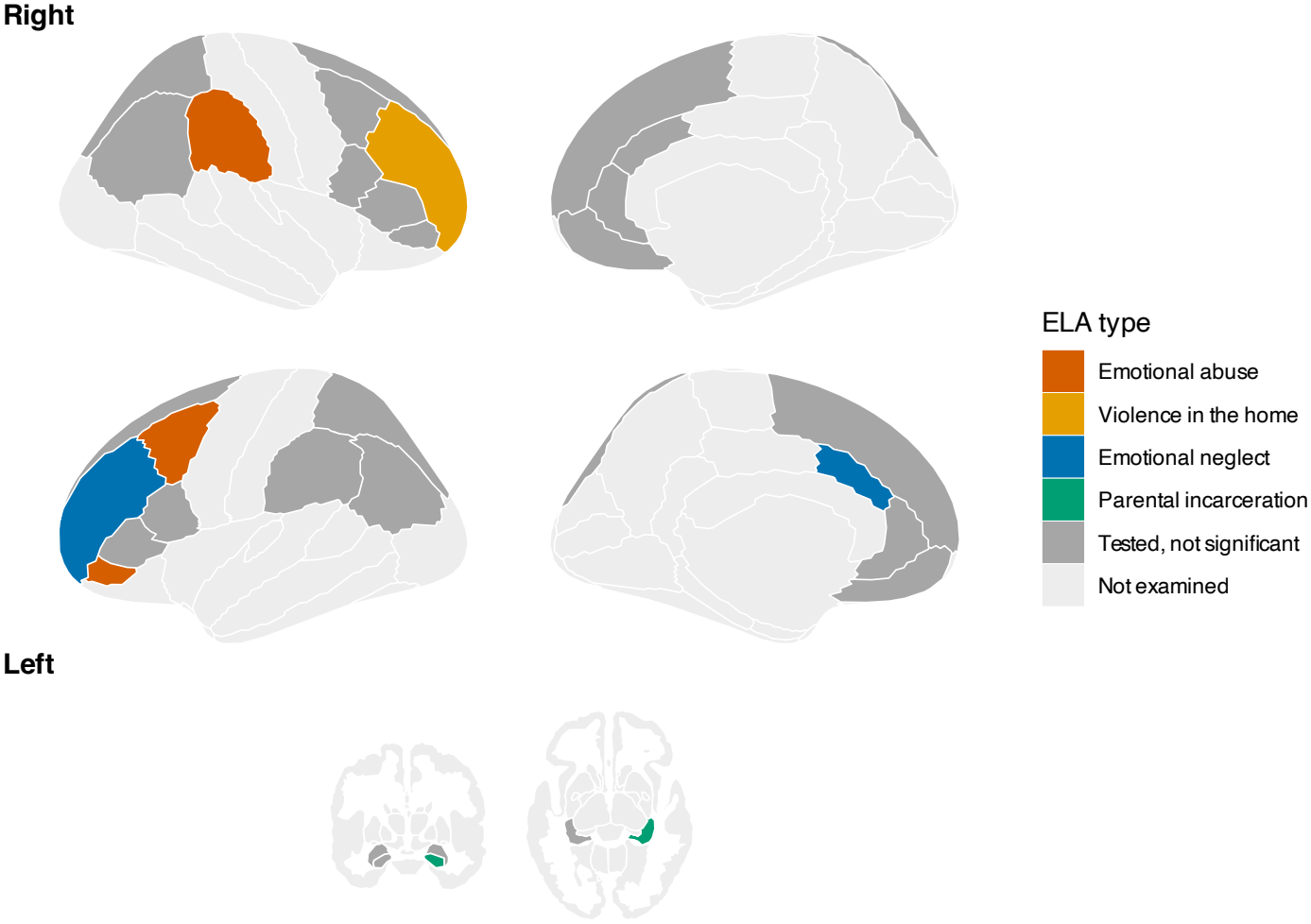
Age-independent associations between ELA type and gray matter volume in corticolimbic and frontoparietal regions. Significant ELA Type main effects in *a priori* regions (FDR corrected across 28 regions). All effects were negative (i.e., smaller GMV with exposure); regions are colored by ELA type. Emotional abuse (red) was associated with smaller GMV in the left pars orbitalis, left caudal middle frontal gyrus, and right supramarginal gyrus. Witnessing violence in the home (orange) was associated with smaller GMV in the right rostral middle frontal gyrus. Emotional neglect (blue) was associated with smaller GMV in the left rostral middle frontal gyrus and left caudal anterior cingulate cortex. Parental incarceration (green) was associated with smaller right hippocampal volume. Dark gray indicates *a priori* regions tested but not significant, including regions in which the ELA Type × Age model was retained; light gray indicates regions not examined. Top row, right hemisphere; middle row, left hemisphere; bottom panel, subcortical regions.

## Discussion

The current study examined the developmental course of ELA frequency and type and their associations with psychopathology and GMV trajectories from ages 9 to 15 years in the ABCD cohort. Consistent with our hypotheses, cumulative ELA increased with age (4) (reflecting cumulative exposure), and ELA types showed heterogeneous age-related changes (18, 88). Higher ELA frequency was associated with greater internalizing *and* externalizing symptoms (5, 24), most strongly at age 9; however, parent-reported symptoms declined rather than increased over time. Contrary to threat-versus-deprivation models, most ELA types were associated with *both* higher internalizing (8 of 10 types) and externalizing (9 of 10 types) symptoms (18, 36). Partially supporting our hypotheses, higher ELA frequency was associated with steeper age-related GMV reductions (e.g., accelerated neurodevelopment), consistent with previous literature on ELA (53, 70), yet most effects were in frontoparietal regions. ELA type-specific GMV associations also did not follow the predicted threat–deprivation pattern.

Our findings support examining ELA longitudinally, as cumulative reported exposure increased with age. Youth from lower-income and lower-parent-education households and youth identified as racial and ethnic minorities experienced more ELAs across ages. These differences likely reflect structural inequities (e.g., economic hardship, caregiver stress, limited access to resources, disproportionate incarceration, barriers to health care) (89–91) rather than characteristics of these group members, and greater ELAs have been linked to both structural and neighborhood-level conditions (36, 92). Caregiver mental health and substance use disorders were the most common ELAs at age 9, consistent with population estimates that approximately one in five and one in eight children, respectively, have a caregiver with these disorders (93–96). Emotional abuse accumulated most rapidly, which may reflect normative increases in parent–adolescent conflict or a developmental shift in parenting with greater use of verbal forms of discipline (97–99). However, emotional abuse and neglect were assessed solely by youth report, and youth and caregivers often disagree about family dynamics (100). Because parent-reported ELA types also increased with age, this rise is unlikely to reflect informant effects alone and may partly reflect youth’s growing capacity to recognize emotionally harmful interactions (101, 102).

Consistent with our hypotheses and with cumulative risk models describing a dose-response relationship between adversity and psychopathology (20), greater ELA frequency was associated with elevated internalizing and externalizing symptoms at ages 9-10 years (9, 13, 18). This association was strongest in late childhood and weakened across early adolescence. In childhood, caregivers play a key role in regulating stress and emotional responses, and parental presence dampens amygdala reactivity and cortisol responses in children but not in adolescents (103–105). Since most ELA types assessed here involve the caregiver, these adversities may be especially impactful in late childhood, and their association with psychiatric symptoms may decline as youth increasingly rely on peers and their own regulatory capacities (106). Additionally, the age-related decline in internalizing symptoms was blunted among females, consistent with the heightened emergence of internalizing disorders for females around mid-adolescence and puberty (107–109). Contrary to threat versus deprivation frameworks (e.g., threat-related ELAs associated with internalizing and deprivation-related ELAs associated with externalizing symptoms), most ELA types were associated with both internalizing and externalizing symptoms, in line with evidence that distinct forms of adversity confer largely transdiagnostic risk rather than risk for specific psychiatric disorders (24, 110, 111). Adversity types may operate through distinct neural mechanisms (e.g., emotional reactivity, cognitive flexibility) that converge on shared transdiagnostic processes (e.g., poor emotion regulation, cognitive control) rather than clear-cut symptom domains (112). Instead, ELA types differed in whether their associations changed with age. Only physical abuse (threat) and physical neglect (deprivation) showed weakened associations over time with both internalizing and externalizing symptoms. Although recognized as separate threat and deprivation adversities, both reflect caregivers violating the expected environment (e.g., providing basic needs and safety) (14, 17, 81), which children depend most heavily on. As youth gain self-care skills and spend more time outside the home, these disruptions in physical caregiving may matter less. In contrast, associations for emotional abuse and neglect did not attenuate with age, potentially because relational experiences continue to impact a child’s development regardless of their physical presence in the home (97, 113). Future work should therefore consider developmental timing, caregiver dependence, and the specific caregiving functions each adversity type disrupts.

Our hypothesis that higher ELA frequency would be associated with altered GMV maturation was partially supported. Age-dependent associations were predominantly frontoparietal, where higher ELA frequency was associated with steeper age-related GMV reductions, which may reflect alterations in the pace of cortical maturation (42, 61), potentially through chronic stress effects on prefrontal structures (114–117). In contrast, for the right hippocampus, ELA frequency was associated with an attenuated age-related increase, which may reflect delayed maturation. Age-independent associations were observed in both networks. The amygdala and hippocampus undergo their most rapid growth earlier in childhood (49, 52), so ELA-related differences may have largely emerged before ages 9 to 10, consistent with the predominance of age-independent associations in these regions. By contrast, frontoparietal regions follow a more protracted course across our study age range, which may explain why age-dependent associations were concentrated here, potentially reflecting accelerated maturation of regions that support cognitive control and executive functioning (53).

Contrary to our hypothesis, type-specific associations with GMV were limited to five ELA types and did not follow the predicted threat–deprivation pattern. Specifically, threat-related exposures (emotional abuse and violence in the home) were associated with smaller frontoparietal GMV, whereas emotional neglect, a deprivation-related exposure, was associated with smaller corticolimbic (cACC) as well as frontoparietal (rMFG) GMV. Our ELA measure was not designed to capture these dimensions and included types (e.g., parental divorce, incarceration) that do not map clearly onto either dimension. Sample characteristics may also contribute, as prior studies testing this framework have used smaller samples, some recruited specifically for exposure to adversity (57, 118), or drawn on the ABCD cohort (62), and have reported only partial or mixed support. Because ELA types frequently co-occur, we modeled them simultaneously to isolate the unique associations of each type with GMV; thus, studies examining single adversity types may overestimate type-specific effects, and several associations have been shown to attenuate after accounting for co-occurring deprivation (57).

This study leveraged up to four annual waves of the ABCD Study to characterize ELA as a *time-varying* exposure in a large, sociodemographically heterogeneous sample of youth, examining both cumulative and type-specific ELAs in relation to simultaneous changes in psychopathology symptoms and gray matter development across late childhood and early adolescence. Several limitations should also be considered. First, ELA endorsements were treated as cumulative (i.e., carried forward at each wave), so these measures cannot distinguish fluctuations in experiencing ELAs or severity of exposure. Second, emotional abuse and neglect relied solely on youth report, which may have contributed to differences in their reported rates. Similarly, parent-reported psychopathology may become less sensitive to youth’s mental health experiences in adolescence, particularly internalizing symptoms (119). Third, neuroimaging analyses were limited to the baseline and 2-year follow-up assessments (approximately ages 9 to 13 years). Fourth, our ELA assessment focused on family- and household-level adversities and did not capture adversities beyond the home, such as community violence, poverty-related deprivation (e.g., food insecurity), and peer victimization (120, 121), or protective factors (e.g., caregiver, peer, or school support) (13, 122–124) that may buffer the effects of adversity. Fifth, because ELA types were modeled individually rather than as threat and deprivation composites, our findings do not formally test dimensional models. Future work should incorporate multi-informant assessments, more sensitive measures of ELA fluctuations and severity, broader contextual factors, and follow-up into later adolescence, and test whether ELA-related changes across neuroimaging measures mediate associations with psychopathology.

This work provides evidence that ELA unfolds dynamically across late childhood and adolescence and is associated with both psychopathology symptoms and gray matter development. Here we found that cumulative exposure to adversity increased with age, and ELA types followed distinct age-related patterns. Greater ELA frequency and most individual ELA types conferred transdiagnostic risk for internalizing and externalizing symptoms, particularly in late childhood. Additionally, greater total ELA frequency was associated with altered gray matter development, particularly in frontoparietal regions, whereas type-specific associations did not align with threat–deprivation models. Together, our findings suggest that adversity is not a single, static exposure and its associations with mental health and brain development vary by age and adversity type. Our findings support moving beyond treating adversity as a single exposure to inform timely, developmentally appropriate interventions that buffer youth against adversity-related stress.

## Disclosures

Dr. Del Giacco reported no biomedical financial interests or potential conflicts of interest. Dr. Rosario reported no biomedical financial interests or potential conflicts of interest. Dr. Ahmadi reported no biomedical financial interests or potential conflicts of interest. Dr. Cardenas-Iniguez reported no biomedical financial interests or potential conflicts of interest. Dr. Kircanski reported no biomedical financial interests or potential conflicts of interest. Dr. Herting reported no biomedical financial interests or potential conflicts of interest.

## Acknowledgments

A special thank you to all participants and their families for their participation in the ABCD Study. Data used in the preparation of this article were obtained from the Adolescent Brain Cognitive Development® (ABCD) Study (https://abcdstudy.org), held in the NIMH Data Archive (NDA). This is a multisite, longitudinal study designed to recruit more than 10,000 children aged 9-10 and follow them over 10 years into early adulthood. The ABCD Study® is supported by the National Institutes of Health and additional federal partners under award numbers U01DA041048, U01DA050989, U01DA051016, U01DA041022, U01DA051018, U01DA051037, U01DA050987, U01DA041174, U01DA041106, U01DA041117, U01DA041028, U01DA041134, U01DA050988, U01DA051039, U01DA041156, U01DA041025, U01DA041120, U01DA051038, U01DA041148, U01DA041093, U01DA041089, U24DA041123, U24DA041147. A full list of supporters is available at https://abcdstudy.org/federal-partners.html. A listing of participating sites and a complete listing of the study investigators can be found at https://abcdstudy.org/consortium_members/. ABCD consortium investigators designed and implemented the study and/or provided data but did not necessarily participate in the analysis or writing of this report. This manuscript reflects the views of the authors and may not reflect the opinions or views of the NIH or ABCD consortium investigators. The ABCD data repository grows and changes over time. The ABCD data used in this report came from NIMH Data Archive for ABCD Release 5.1 (https://nda.nih.gov/study.html?id=2313) (DOI: <u>10.15154/cqdy-5453</u>).

## AI Contributions/Acknowledgements

The authors used AI tools, Claude (Anthropic), to assist with improving sentence clarity throughout the manuscript and with code debugging, organization, and clarity. All scientific content, analyses, and interpretations are the sole responsibility of the authors.

## Funding

Research described in this article was supported by the National Institutes of Health grants [NIDA: U01DA041048 (M.M.H); NIA: T32AG000037 (M.A.R)].

## Data availability

The dataset used in this study can be obtained with authorization from https://nda.nih.gov/abcd. Application and approval of an NDA form are required. The data were collected and made publicly available according to the guidelines, and approval was provided by the local ethics committee for the ABCD consortium and its data collection sites.

## Author Contributions

**Amanda C. Del Giacco**: Conceptualization, Data curation, Methodology, Formal analysis, Project administration, Writing - Original draft & editing, Visualization. **Michael A. Rosario**: Conceptualization, Writing - Original & editing. **Hedyeh Ahmadi**: Methodology, Writing - Review & editing. **Carlos Cardenas-Iniguez**: Writing - Review & editing. **Katharina Kircanski**: Conceptualization, Writing - Review & editing. **Megan M. Herting**: Funding acquisition, Conceptualization, Methodology, Supervision, Project administration, Writing - Original & editing.

## Notes

### Competing Interest Statement

The authors have declared no competing interest.

