## Supplemental Materials for "How Frequency and Type of Early Life Adversities Shape Psychopathology Symptoms and Gray Matter Volume Across Early Adolescence"

**Table of Contents**

**Supplementary Methods**

**Supplementary Figures**

**Supplementary Tables** are in the file **BP_Supplemental_tables_12082026.xlsx**

**Supplementary Methods**

*Adolescent Brain Cognitive Development (ABCD) Sample*

Participants were recruited primarily through a stratified probability sample of elementary schools (public, private, and charter) within the catchment areas of 21 US sites, selected to approximate the sociodemographic composition of US 9- to 10-year-olds (1). Four study sites also used birth registries to oversample twins (2). Though the ABCD Study baseline cohort made substantial attempts to match the sample in terms of age, sex assigned at birth, and household size to the American Community Survey, it should *not* be described as a nationally representative US youth population. The ABCD Study baseline cohort has an under-representation of rural families, an over-representation of families with higher household incomes, an over-representation of families with caregivers who achieved higher levels of education, and a bias towards individuals who voluntarily participate in research (3). Child exclusion criteria included limited child English proficiency, premature birth (gestational age <28 weeks or birthweight <1,200 grams), MRI incompatibility, or current diagnoses of schizophrenia, moderate-severe autism spectrum disorder, intellectual disability, substance use disorder, or major medical concerns (1, 4). For the present study, participant exclusion included youth participants from site 22, due to the small number of participants that were enrolled at baseline and transferred to other sites or removed from the study; youth participants whose caregivers reported their children were assigned intersex at birth; and youth participants who did not pass ABCD MRI imaging quality control procedures or presented with incidental radiological findings on MRI. Additionally, participants were also excluded if they had missingness in our chosen primary variables. To meet statistical modeling assumptions and reduce nonindependence, we randomly selected one child from each family. See **Supplemental Figure 1** below for more details.

*Early Life Adversity Measure*

The early life adversity (ELA) frequency and type scores were generated from a combination of nine self-reported and caregiver-reported assessments. The ELA frequency and type scores were developed from a combination of questions from the computerized Kiddie Schedule of Affective Disorders and Schizophrenia (KSADs-COMP) (5), Children’s Report of Parent Behavior Inventory (CRPBI) (6), Life Events Scale (LES) (7-9), Family Environment Scale (FES) (10, 11), Adult Self Report (ASR) (12, 13), PhenX Neighborhood Crime and Safety Scale (10), and family history and demographics questionnaires (4, 7). For assessments without binary outcomes, such as the ASR, a clinical cut-off of ≤ 64 was assigned a ‘0’ and ≥ 65 a ‘1’, in line with clinical cutoffs. As previously published (14), once an ELA event is endorsed, it is carried forward. If a specific ELA type was not endorsed at baseline but endorsed later (i.e., year 2), this represents a change in ELA type and ELA frequency. These ELA measures were developed by another ABCD consortium group to align with the well-validated adverse childhood experiences (ACEs) questionnaire using existing ABCD Study items. As such, the ELA measure was not a central focus of the study’s original aims and carries limitations. Notably, the ELA domains were collected across varying time points in the ACBD Study protocol and were derived from a *combination* of caregiver and youth reports. Some ELA types were not assessed via youth report (e.g., parental mental illness, sexual abuse) at earlier ages (**Supplemental Figure 2**). Therefore, we elected to use the ELA measure based on a combination of reports ("OR") rule, which aims to maximize data availability. As a result, ELA exposures derived exclusively from caregiver reports at earlier time points may underestimate traditional ACE assessments.

*Covariates*

All regression models included fixed effects for age, sex assigned at birth, race/ethnicity, time-varying household income, and time-varying highest parental education. Caregivers reported youth participants' race and ethnicity using a single item for race and a separate item for Hispanic/Latino ethnicity. Participants were classified into one of the following categories: White (non-Hispanic), Black (non-Hispanic), Hispanic/Latino, and Asian/Other. The “Other” category includes participants who were parent-identified as American Indian/Native American, Alaska Native, Native Hawaiian, Guamanian, Samoan, Other Pacific Islander, or Other Race. Annual household income (“<$50,000 USD”, “> $50,000 - <$100,000 USD”, “≥$100,000 USD”, “Decline to answer/Don't know”) and highest parental education (“<High school diploma/GED”, “High school diploma/GED”, “Bachelor's degree”, “Some College”, or “Post Graduate Degree”) were also included as separate covariates using the listed categorical levels. We included sex assigned at birth, given ELA type differences across sex (15, 16), as well as race/ethnicity, family income, and highest parental education to account for the higher exposure to ELA often found among structurally disadvantaged groups (17). Additional covariates exclusively for gray matter structural analyses included handedness, scanner manufacturer, and scanner serial number to account for noted differences in scanner parameters (18, 19) and uniqueness related to brain organization (20).

*Regression Model Building by Aim*

Developmental change in ELA frequency (Aim 1a). To test whether ELA frequency increased with age and whether individuals differed in their rate of accumulation, ELA frequency was modeled using a linear mixed-effects model with age (centered at 9 years) as the primary predictor. Random intercepts were specified for site and participant, and a participant-level random slope for age was evaluated to capture individual differences in rate of change. Inclusion of the random age slope significantly improved model fit relative to a random-intercepts-only model (**Supplemental Table 1**) and was therefore retained.

ELA_frequency ~ Age_c + Sex + Race_ethnicity + Income + Parent_education + (1 | Site) + (1 + Age_c | Participant)

Developmental change in ELA type (Aim 1b). To examine whether exposure to each ELA type increased across development, and whether rates of increase differed across types, a binomial generalized linear mixed-effects model was used with the *glmer* function (21). Data were restructured into long format, with one row per participant, assessment wave, and ELA type, such that the outcome was a binary indicator of whether the participant had been exposed to that ELA type by that wave (0 = unexposed, 1 = exposed). Fixed effects included age (centered at 9 years), ELA type (10-level factor), and their interaction, which allowed the age-related change in log-odds of exposure to vary across ELA types. A participant-level random slope for age was evaluated but not retained due to a singular fit (**Supplement Table 1**). Type-specific age slopes were estimated from the fitted model using the emmtrends function in the *emmeans* package (22), with covariates averaged across levels. Slopes were estimated on the log-odds scale and exponentiated to yearly odds ratios. Pairwise differences in slopes between ELA types were tested using contrasts of the estimated trends, expressed as ratios of yearly odds ratios, with *p*-values FDR-corrected across all comparisons.

ELA_type_exposed ~ Age_c * ELA_type + Sex + Race_ethnicity + Income + Parent_education + (1 | Site) + (1 | Participant)

ELA frequency and psychopathology symptoms (Aim 2a). The Child Behavior Checklist (CBCL) internalizing and externalizing symptoms were modeled using generalized linear mixed-effects models in the glmmTMB package (23), with random intercepts for site and participant and a participant-level random slope for age, consistent with the ELA frequency models. Because symptom counts were overdispersed, a negative binomial distribution with a log link was selected over a Poisson distribution based on model fit statistics (**Supplemental Table 2**). Additionally, an ELA Frequency × Age interaction was included to test whether associations between ELA frequency and symptoms changed across development. Given well-documented sex differences in internalizing and externalizing symptoms across childhood and adolescence, an Age × Sex interaction was also included (24).

CBCL_int_ ~ Age_c * ELA_frequency + Age_c * Sex + Race_ethnicity + Income + Parent_education + (1 | Site) + (1 + Age_c | Participant

CBCL_ext_ ~ Age_c * ELA_frequency + Age_c * Sex + Race_ethnicity + Income + Parent_education + (1 | Site) + (1 + Age_c | Participant)

ELA type and psychopathology symptoms (Aim 2b). ELA type models used the same negative binomial structure and random effects as the ELA frequency and psychopathology models above. All ten ELA types and their interactions with age were entered simultaneously in a single model, so that each type’s association with symptoms was estimated independent of co-occurring ELA type exposures.

CBCL_int_ ~ Age_c * (Physical_abuse + Sexual_abuse + Emotional_abuse + Physical_neglect + Emotional_neglect + Divorce + Violence + Parent_mental_health + Parent_incarceration + Parent_SUD) + Age_c * Sex + Race_ethnicity + Income + Parent_education + (1 | Site) + (1 + Age_c | Participant)

CBCL_ext_ ~ Age_c * (Physical_abuse + Sexual_abuse + Emotional_abuse + Physical_neglect + Emotional_neglect + Divorce + Violence + Parent_mental_health + Parent_incarceration + Parent_Substance_use) + Age_c * Sex + Race_ethnicity + Income + Parent_education + (1 | Site) + (1 + Age_c | Participant)

ELA frequency and gray matter volume (Aim 3a). Associations between ELA frequency and GMV were examined using linear mixed-effects models fit separately for each of the 28 *a priori* regions of interest (ROI). Neuroimaging data from two timepoints (baseline and 2-year follow-up) were included because the third neuroimaging scan from Year 4 was not complete for this data release. With only two observations per participant, random slopes for age could not be reliably estimated. Models therefore included random intercepts for site and participant only. GMV models additionally adjusted for handedness, MRI scanner manufacturer, and scanner serial number. For each ROI, a main-effects model was compared with a model including an ELA Frequency × Age interaction using likelihood ratio tests, with *p*-values FDR-corrected across 28 regions. The interaction model was retained when it significantly improved model fit, which occurred in 13 of the 28 regions (**Supplemental Table 3**); otherwise, the main-effects model was retained for the remaining 15 regions. Results for each ROI are reported and interpreted once in the better-fitting, retained model.

GMV_z_SFG_ ~ Age_c * ELA_frequency + Sex + Race_ethnicity + Income + Parent_education + Handedness + Scanner_manufacturer + Scanner_serial + (1 | Site) + (1 | Participant)

ELA type and gray matter volume (Aim 3b). ELA type models followed the same model selection procedure as the ELA frequency models. All ten ELA types were entered simultaneously as in the psychopathology models. Likelihood ratio tests indicated that the model including Age × ELA Type interactions improved model fit in 2 of the 28 *a priori* regions (**Supplemental Table 3**).

GMV_z_SFG_ ~ Age_c * (Physical_abuse + Sexual_abuse + Emotional_abuse + Physical_neglect + Emotional_neglect + Divorce + Violence + Parent_mental_health + Parent_incarceration + Parent_SUD) + Sex + Race_ethnicity + Income + Parent_education + Handedness + Scanner_manufacturer + Scanner_serial + (1 | Site) + (1 | Participant)

**Supplemental Figure 1. CONSORT Diagram.** Details about the inclusion and exclusion criteria for our analytical sample across each aim.

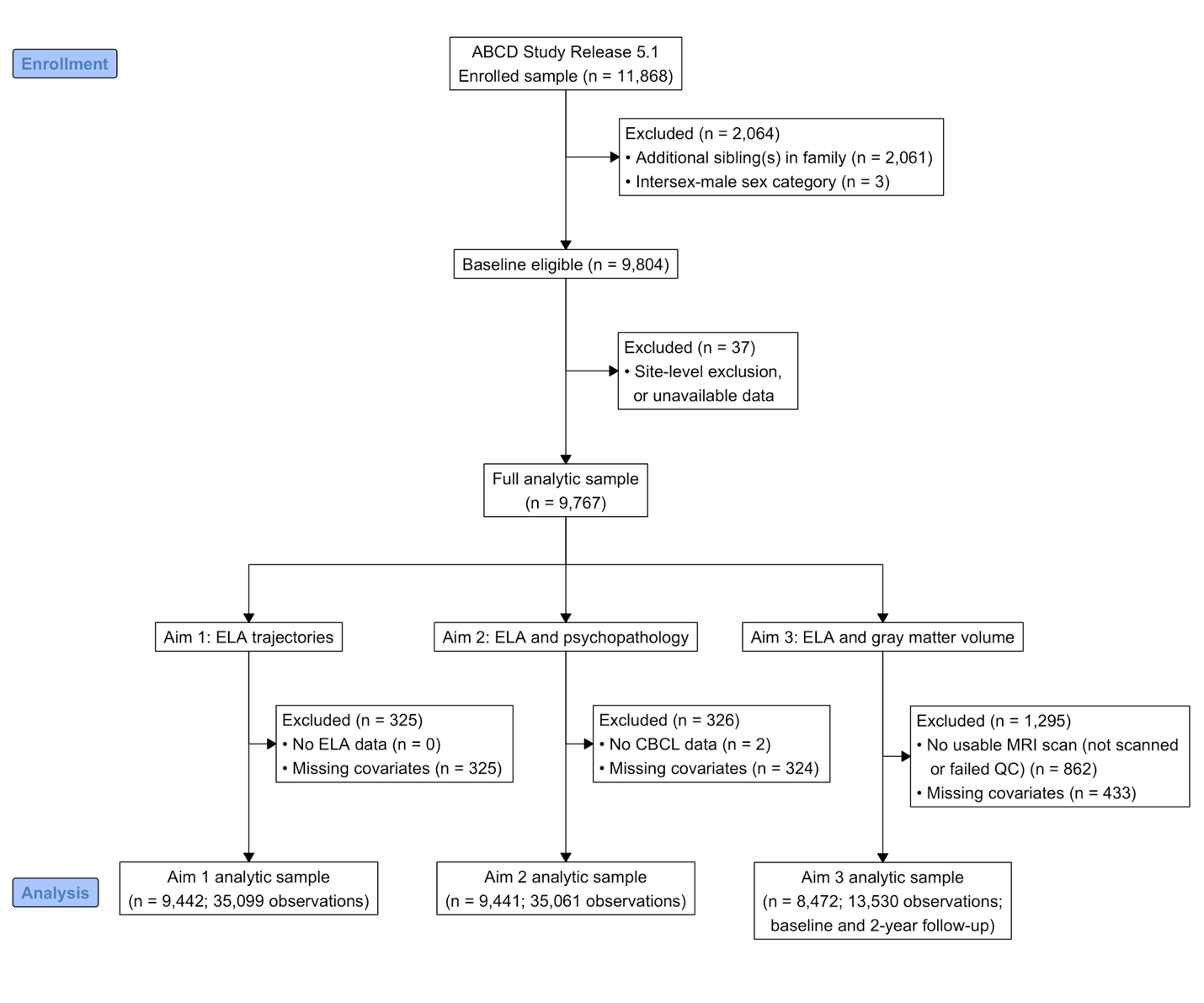
**Supplemental Figure 2. Early life adversity (ELA) type collection timeline.** ELA information was collected at varying time points throughout the ABCD Study from baseline to year 3. The chart shows if there was new data collected at each year of data collection, the number of questions asked to address each type, the questionnaire used to determine exposure, and informant source.

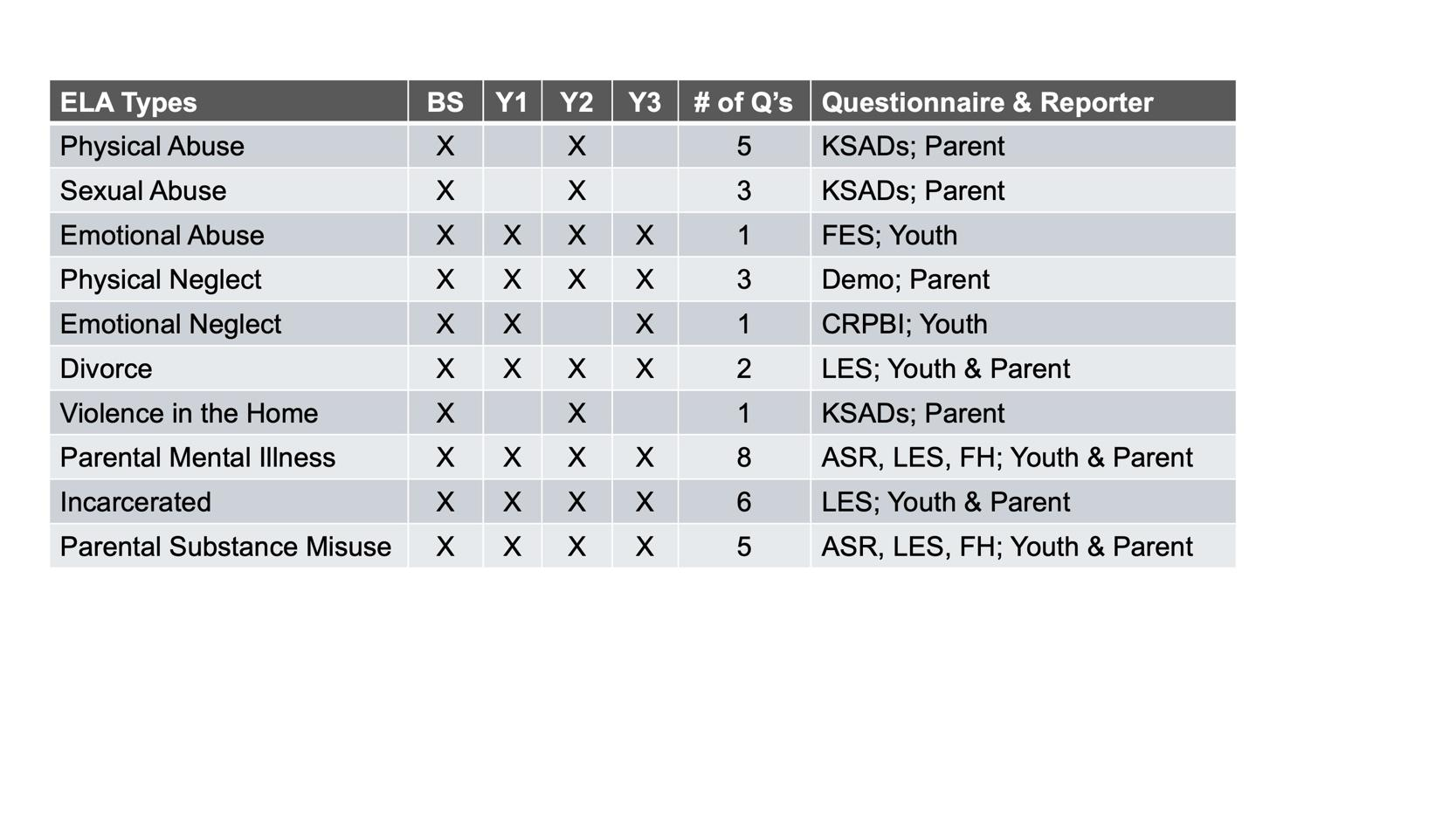

*Note.* The number of questions for each type remained the same across years except for parental mental illness (# of Q’s: Y1=2, Y2=3, Y3=2) and parental substance misuse (# of Q’s: Y1=2, Y2=3, Y3=2).

*Abbreviations.* ELA = early life adversity; BS = baseline; Y1 = year 1; Y2 = year 2; Y3 = year 3; # of Q’s = number of questions summed to determine endorsement of each ELA type; KSADs = Computerized Kiddie Schedule of Affective Disorders and Schizophrenia; FES = Family Environment Scale; Demo = Demographics; CRPBI = Children’s Report of Parent Behavior Inventory; LES = Life Events Scale; ASR = Adult Self Report; FH = Family History; Parent = parent-report; Youth = youth-report.

**Supplemental Figure 3. *A priori* brain regions of interest (ROIs).** These ROIs were selected for analyses corresponding to the corticolimbic and frontoparietal networks. The top illustrates the ROIs displayed on their atlases, with cortical regions from the Desikan-Killiany atlas (25) (top) and subcortical regions on the Aseg atlas (26) (bottom). The ROI chart shows the ROIs regions, corresponding network label, ROI abbreviations, ABCD 5.1 data release variable name, and corresponding atlas.

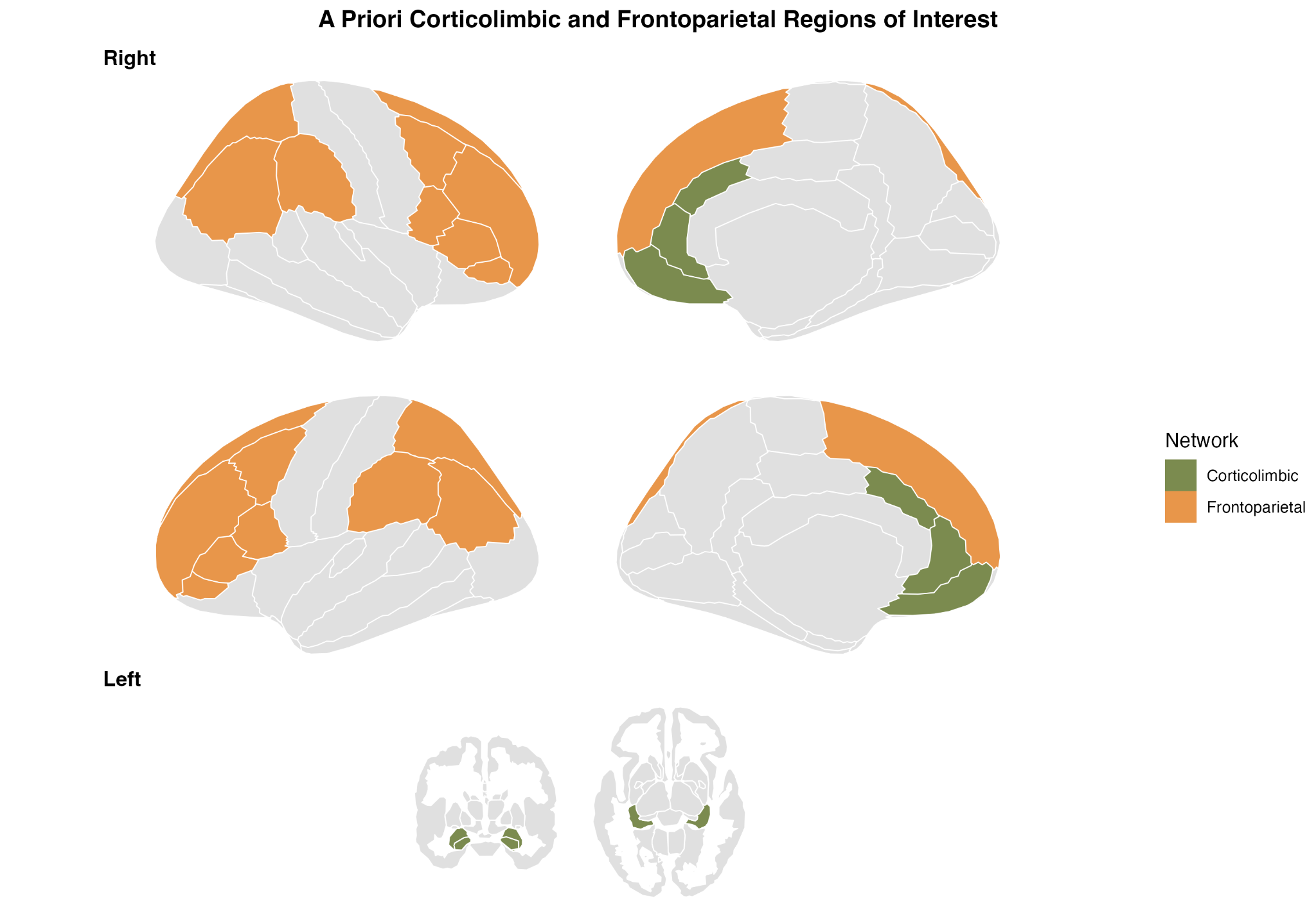

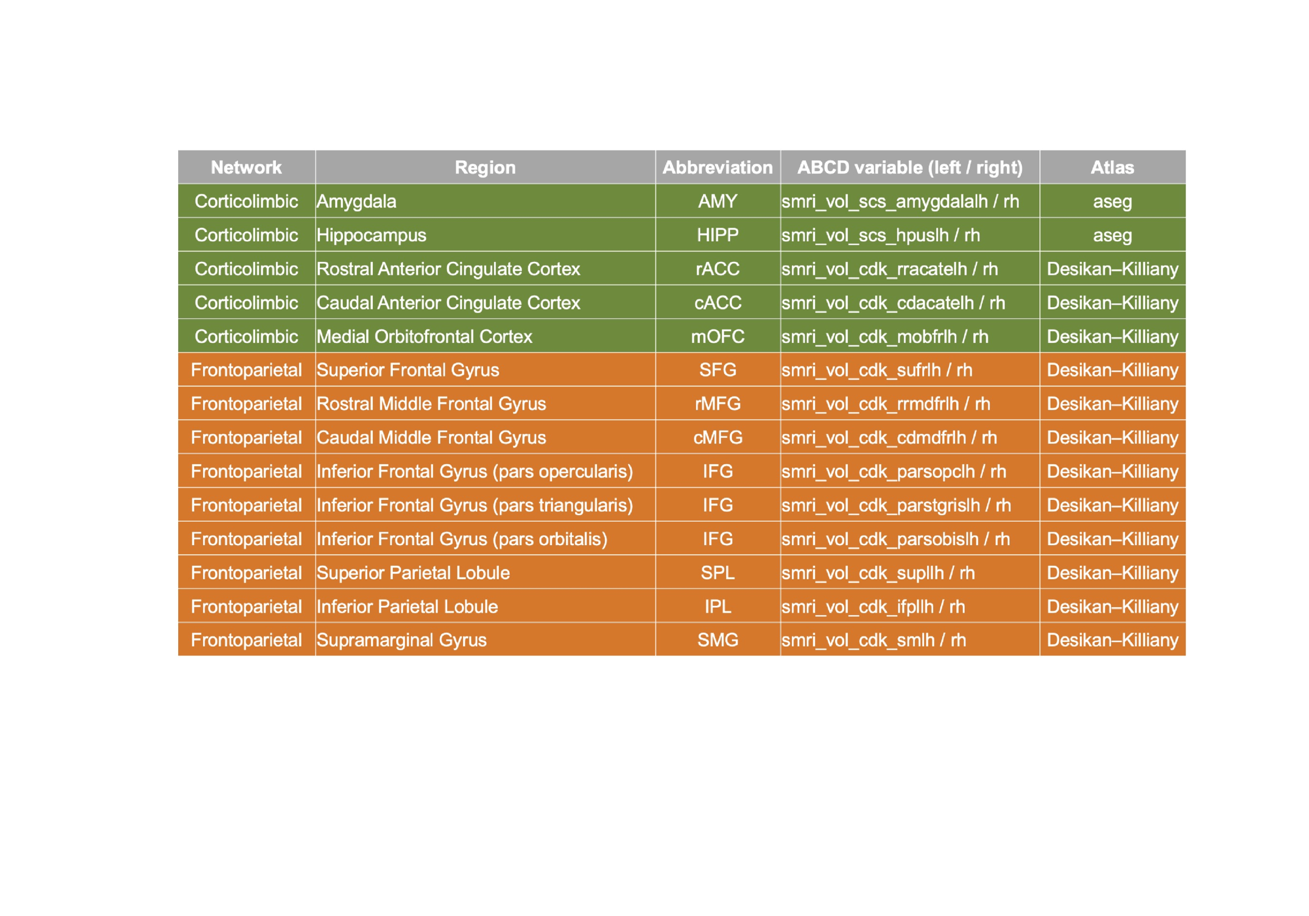

**Supplemental Figure 4. Developmental trajectories: ELA Frequency-by-Age associations with gray matter volume across frontoparietal regions and the right hippocampus.** In frontoparietal regions, higher cumulative ELA was associated with steeper age-related declines in GMV. In the right hippocampus, higher cumulative ELA was associated with an attenuated age-related increase in volume. Lines show model-predicted GMV (mm³) from ages 9 to 13 years for youth exposed to 0, 2, 4, or 6 ELAs. Predictions are from linear mixed-effects models adjusted for sex, race/ethnicity, household income, caregiver education, handedness, scanner manufacturer, and scanner serial number, with random intercepts for site and participant. Predictions are shown at the reference levels of categorical covariates; each panel has its own y-axis scale because regional volumes differ in size. Shaded bands represent 95% confidence intervals.

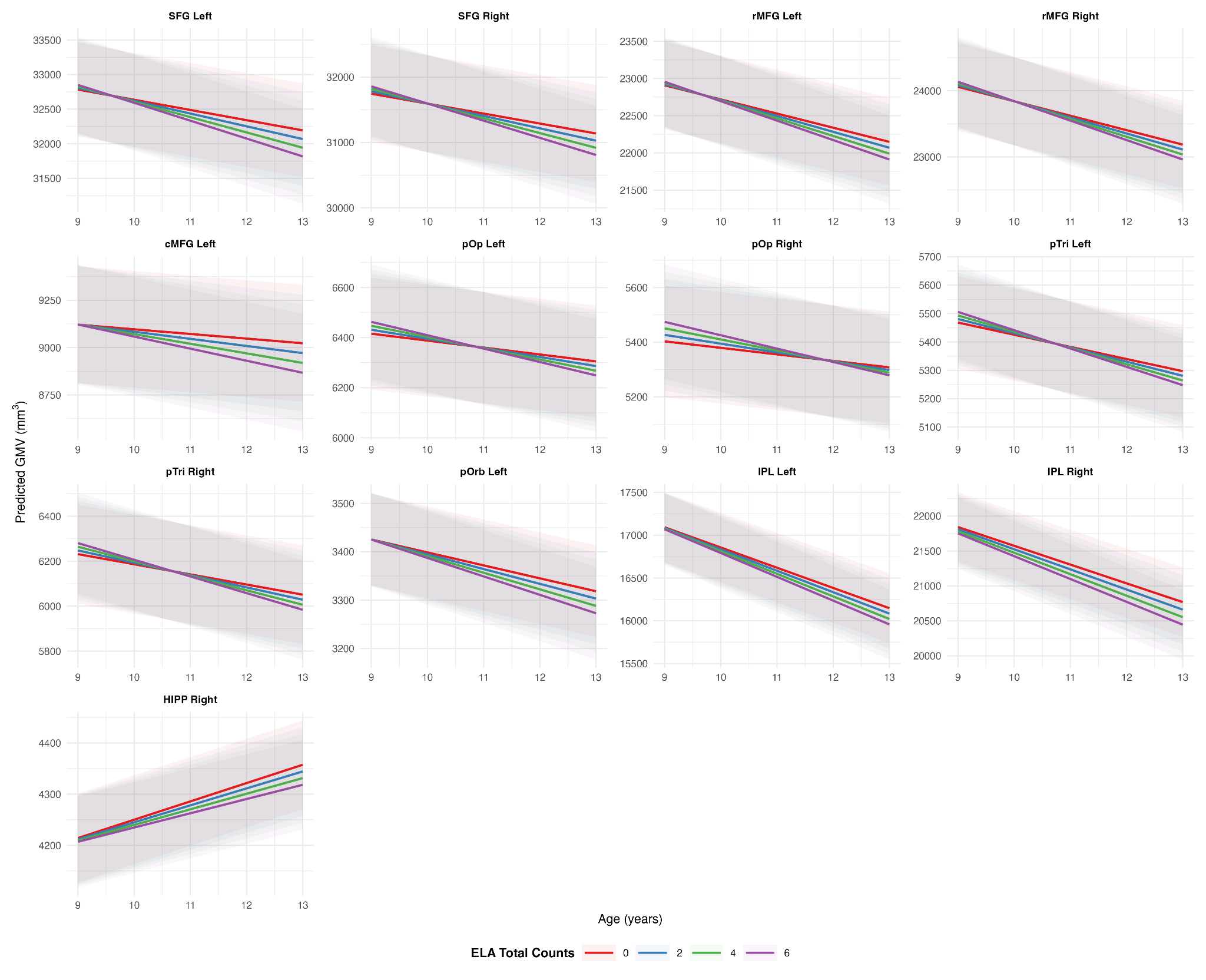

Region of interest abbreviations: SFG = superior frontal gyrus; rMFG = rostral middle frontal gyrus; cMFG = caudal middle frontal gyrus; pTri = pars triangularis; pOp = pars opercularis; pOrb = pars orbitalis; IPL = inferior parietal lobule; HIPP = hippocampus.

**Supplemental Figure 5. Exploratory whole-brain analyses: ELA frequency main and interaction effects.** Whole-brain analyses were conducted to see the effect of ELA frequency in regions outside the a priori corticolimbic and frontoparietal ROIs. All *a priori* findings (11 main effects and 13 interactions; Fig. 5) remained significant in the whole-brain analysis. These regions are shown in gray; colored regions show additional effects identified only in the whole-brain analysis (28 main effects and 12 interactions). (Top) Main effects showed that higher cumulative ELA was associated with smaller GMV independent of age across subcortical, parietal, temporal, occipital, cingulate, frontal, and cerebellar regions (β = −0.035 to −0.012). (Bottom) ELA Frequency × Age interactions showed that higher cumulative ELA was associated with steeper age-related declines in GMV, predominantly in the temporal cortex, with additional effects in frontal and cingulate cortices and the left pallidum (β = −0.013 to −0.005). Colors show standardized coefficients (β) for effects significant after FDR correction across 84 gray matter regions; darker colors indicate more negative effects.

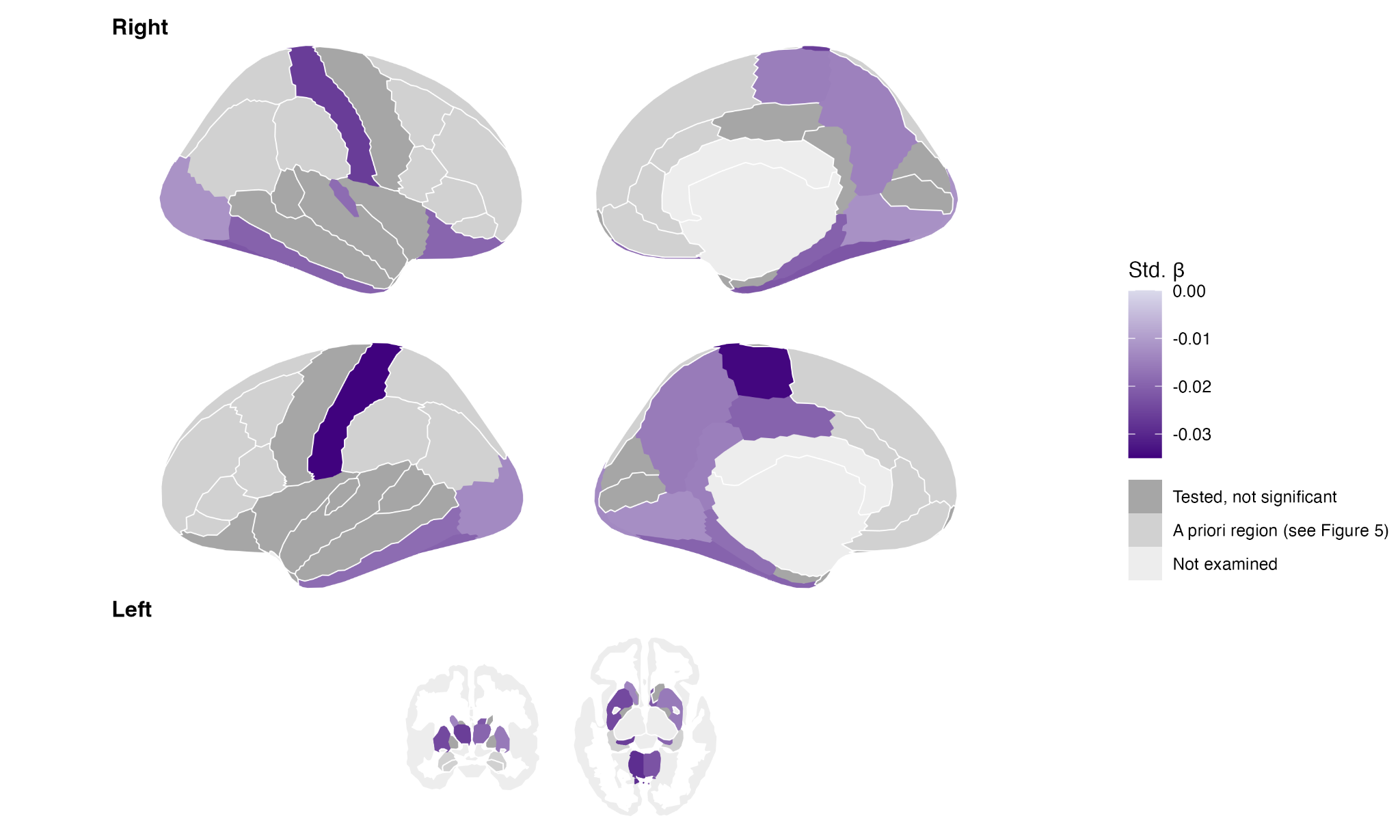

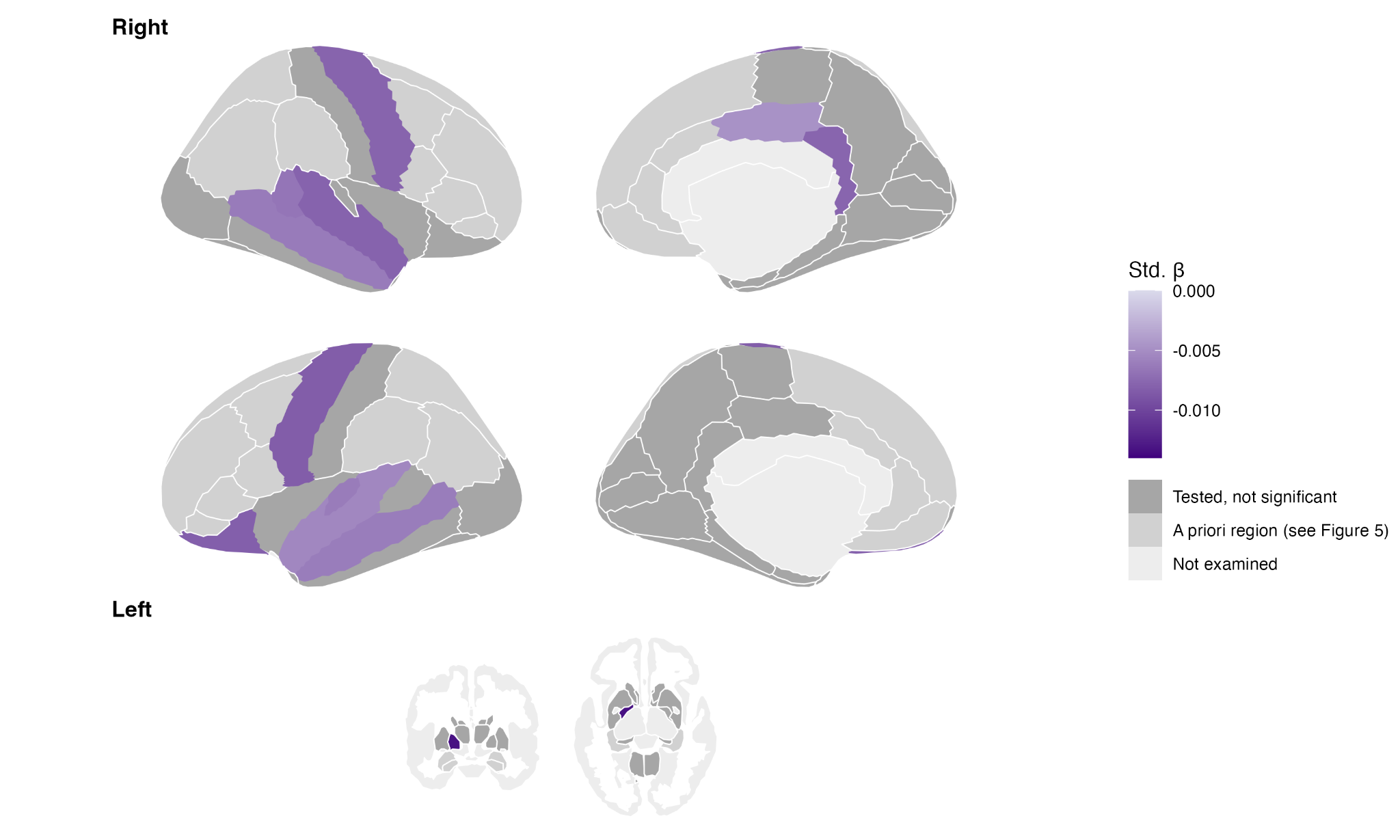

**Supplemental Figure 6. Exploratory whole-brain developmental trajectories: ELA Frequency-by-Age associations with gray matter volume across non-*a priori* regions.**

Predicted GMV across ages 9 to 13 for youth exposed to 0, 2, 4, and 6 ELAs in the 12 regions outside the *a priori* ROIs with significant ELA Frequency × Age interactions (FDR-corrected across 84 regions). In temporal, cingulate, and left lateral orbitofrontal regions, higher ELA was associated with steeper age-related GMV declines. In the bilateral precentral gyrus, GMV was stable at low ELA but declined at higher ELA frequency. In the left pallidum, higher ELA frequency was associated with attenuated age-related increases. Predictions are from linear mixed-effects models adjusted for sex, race/ethnicity, household income, parental education, handedness, and scanner manufacturer and serial number, with random intercepts for site and participant, and are shown at the reference levels of categorical covariates; each panel has its own y-axis scale. Shaded bands represent 95% confidence intervals.

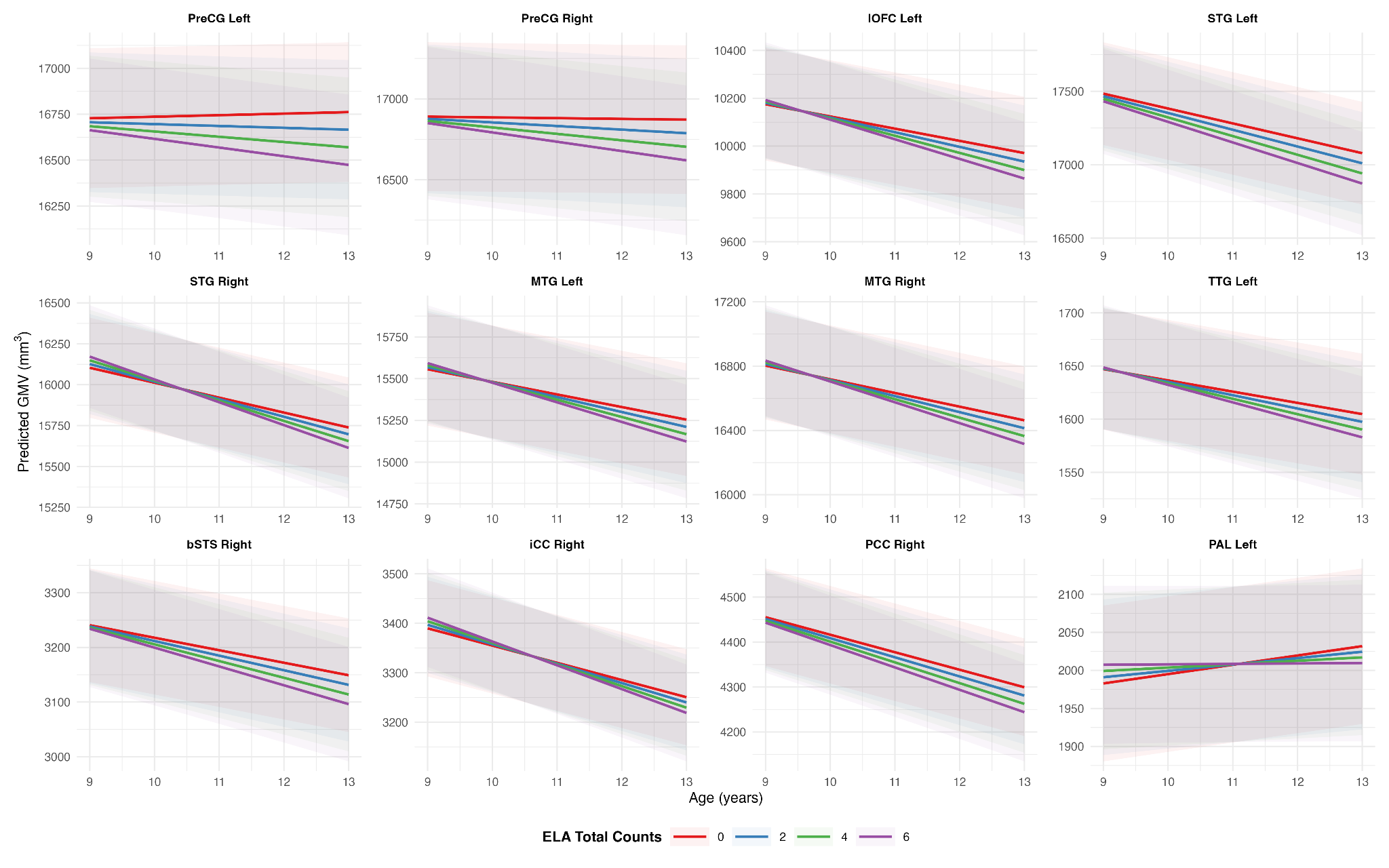

Region of interest abbreviations: PreCG = precentral gyrus; lOFC = lateral orbitofrontal cortex; STG = superior temporal gyrus; MTG = middle temporal gyrus; TTG = transverse temporal gyrus; bSTS = banks of the superior temporal sulcus; iCC = isthmus cingulate cortex; PCC = posterior cingulate cortex; PAL = pallidum.

**Supplemental Figure 7. Exploratory whole-brain analyses: ELA type main effects on gray matter volume.** Maps show ELA types with significant associations in regions outside the *a priori* corticolimbic and frontoparietal ROIs (FDR corrected across 84 gray matter regions), with all 10 ELA types modeled simultaneously. All associations were negative, indicating smaller GMV with exposure. (A) Emotional abuse was associated with smaller GMV in the bilateral postcentral and precentral gyri and the left cerebellar cortex. (B) Emotional neglect was associated with smaller GMV in the right thalamus, right parahippocampal gyrus, and bilateral insula. (C) Witnessing violence in the home was associated with smaller GMV across temporal regions (left fusiform, right middle and inferior temporal, and bilateral superior temporal gyri), the left lingual gyrus, and the left cerebellar cortex. (D) Parental incarceration was associated with smaller GMV in the left precentral and postcentral gyri. The main-effects model was retained in all 84 regions, so no ELA Type × Age effects are shown. Colors show standardized coefficients (β) on a shared scale across maps; darker colors indicate more negative effects. Dark gray indicates regions tested but not significant; middle gray indicates *a priori* regions; light gray indicates regions not examined. Within each map: top row, right hemisphere; middle row, left hemisphere; bottom row, subcortical regions.

**A.**

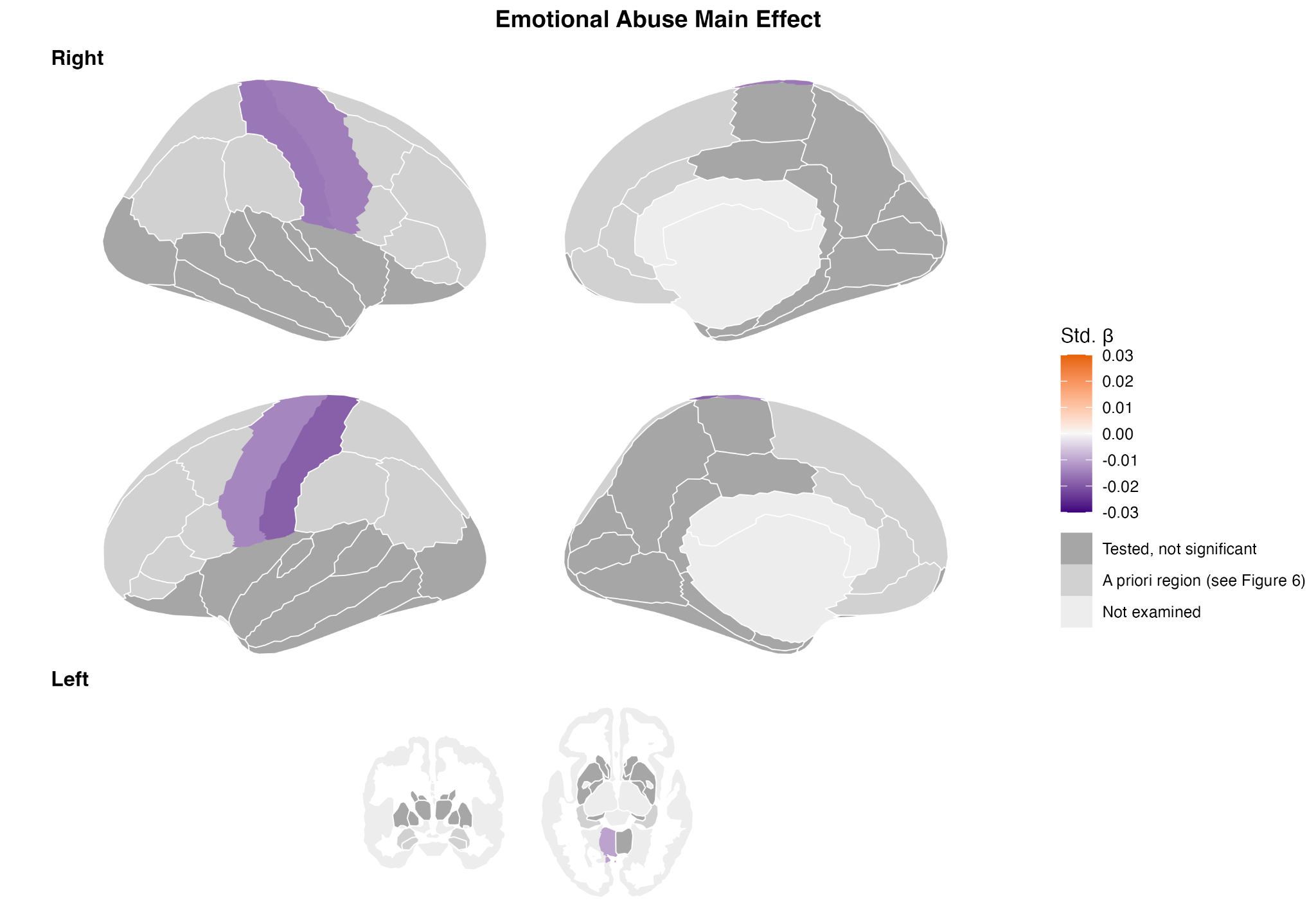

**B.**

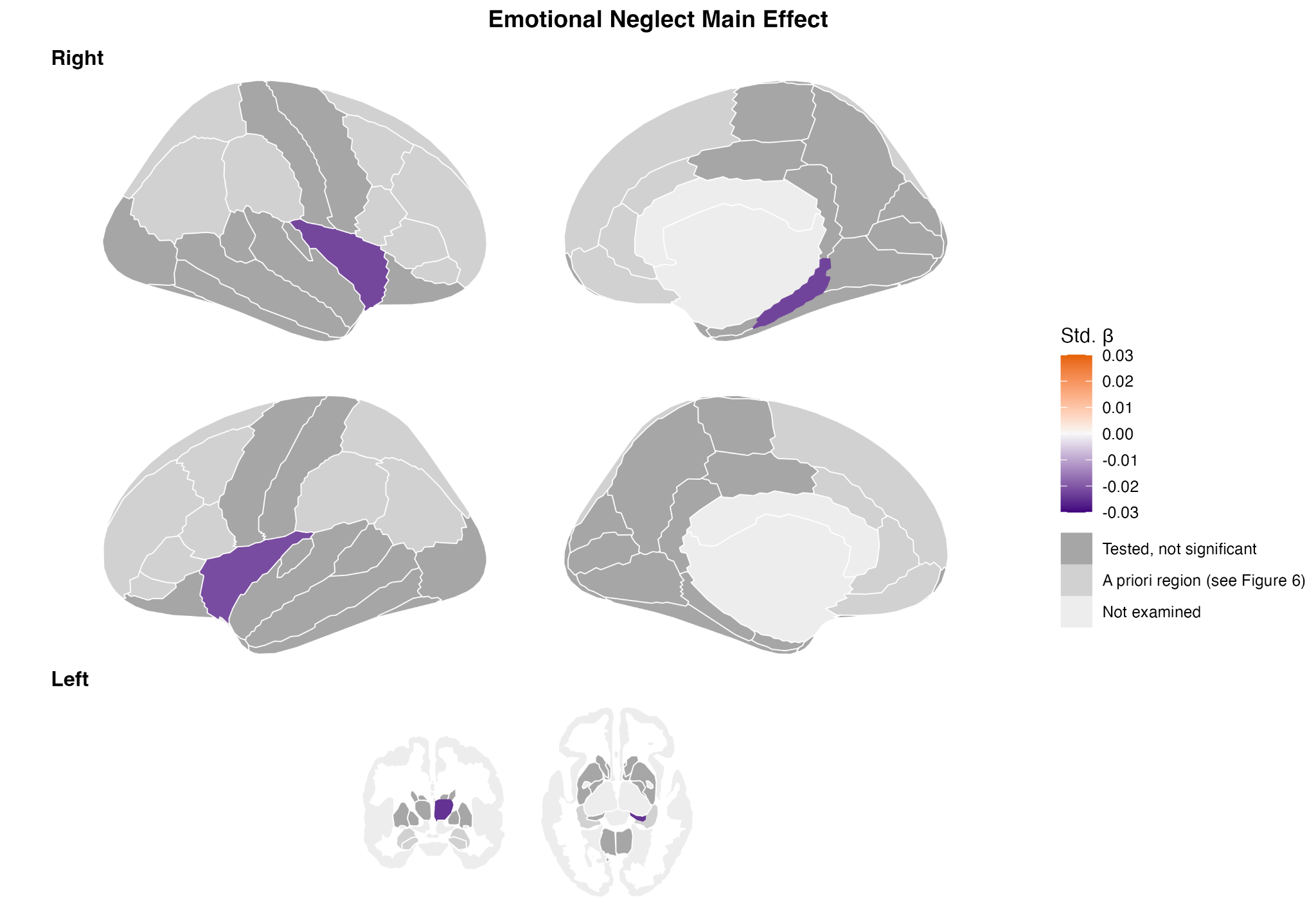

**C.**

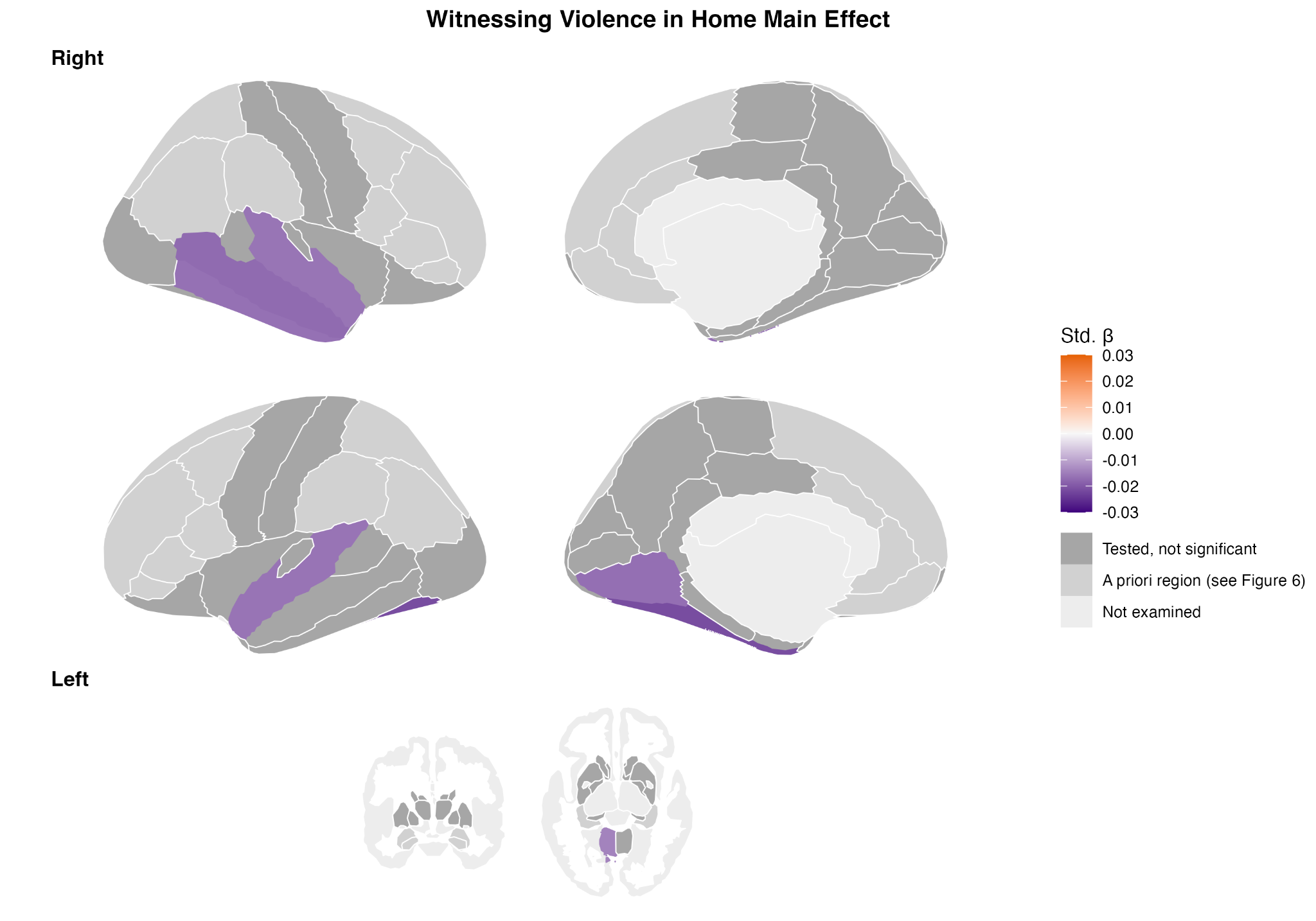

**D.**

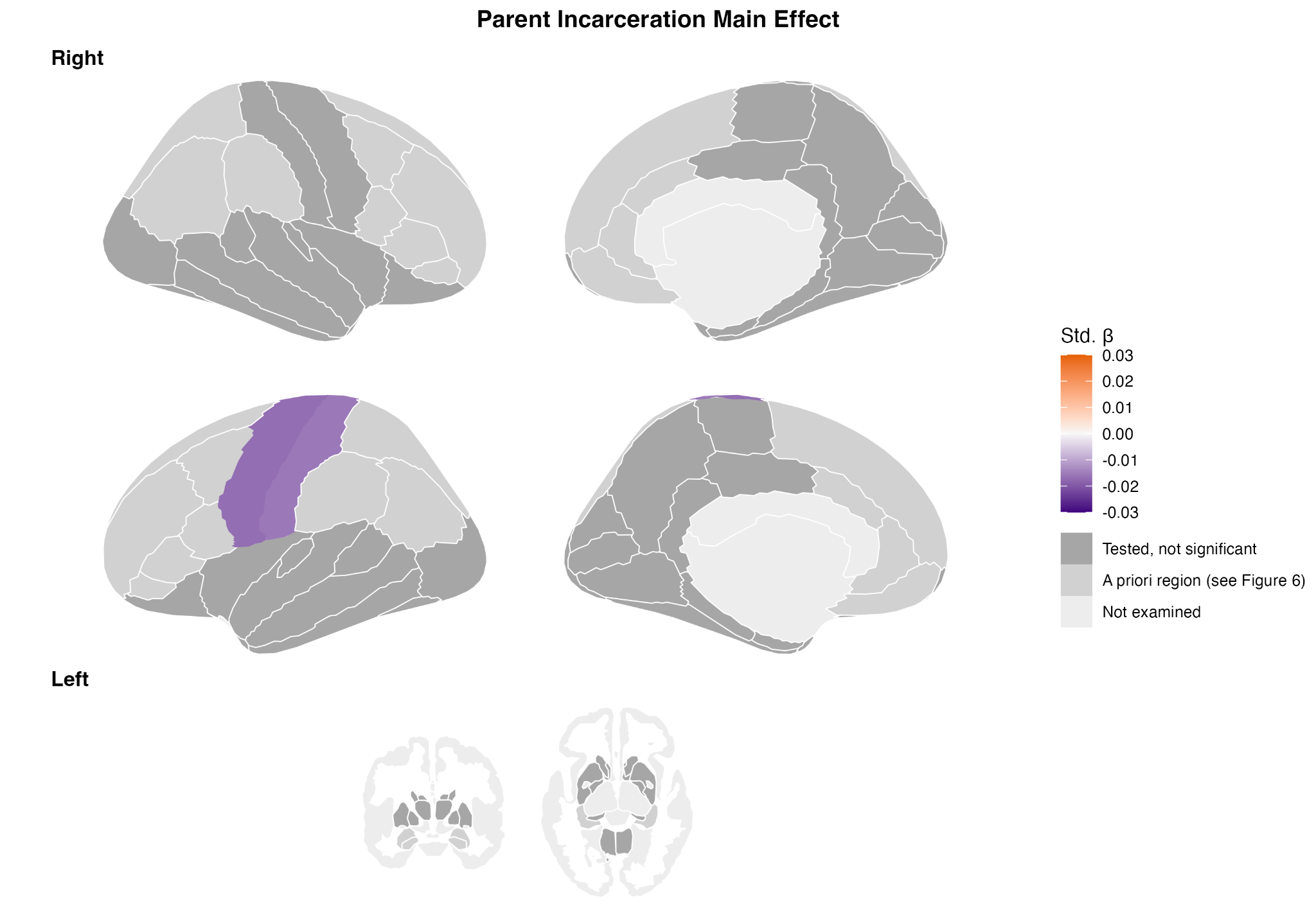
